# Dynamic structural mechanism underlying biosynthesis of cytidine-diphosphate diacylglycerol by rice CDS1

**DOI:** 10.64898/2026.12.18.775166

**Authors:** Yi Yang, Xiuying Liu, Zhenfeng Liu

## Abstract

Cytidine-5′-diphosphate-diacylglycerol (CDP-DAG) synthase (CDS) catalyzes the formation of CDP-DAG and pyrophosphate (PPi) from phosphatidic acid (PA) and cytidine triphosphate (CTP). The enzyme is crucial for anionic phospholipid biosynthesis, cellular growth and development of prokaryotic and eukaryotic organisms. In plants, mutations of the CDS-encoding gene (e.g. *CDS1*) enhanced their resistance to multiple pathogens, including the fungus causing blast in rice. Here we report the cryo-EM structures of CDS1 from *Oryza sativa* (*Os*CDS1) in complex with substrate or product molecule/molecules, representing five distinct states of the catalytic process. *Os*CDS1 forms a homodimer with the transmembrane domains stabilized by a lipid-filled interface and the carboxy-terminal domains intertwining with each other. Remarkably, three transitional-state complexes have been resolved in a carefully controlled on-grid reaction mixture. They contain two substrates (CTP and PA) or two products (CDP-DAG and PPi) trapped in the active site and exhibit subtle but evident conformational changes. The results provide solid structural and biochemical frameworks for phospholipid biosynthesis research and future engineering of disease-resistant rice varieties.

## Main

Phospholipid metabolism is pivotal for membrane homeostasis, signal transduction, and stress responses^1–3^. Cytidine-5′-diphosphate-diacylglycerol (CDP-DAG) synthases (CDS) are integral membrane enzymes that catalyze the conversion of phosphatidic acid (PA) and cytidine triphosphate (CTP) into CDP-DAG and pyrophosphate (PPi)^4^. In bacteria, CDP-DAG serves as a precursor for biosynthesis of major phospholipids, including phosphatidylglycerol (PG), phosphatidylserine (PS), cardiolipin (CL), and phosphatidylethanolamine (PE)^4,5^. In eukaryotes, CDP-DAG is primarily utilized by various enzymes to synthesize phosphatidylinositol (PI)^6^, PG^7^, and CL^8^. Eukaryotic CDS isoforms reside in the endoplasmic reticulum (ER) or plastids^9–11^, whereas mitochondrial CDP-DAG synthesis is driven by the peripheral membrane enzyme TAM41/TAMM41^12^.

In plants, the synergistic interplay between phospholipid signaling and membrane trafficking plays a crucial role in plant immunity^13^. Specifically, phosphatidylinositol 4,5-bisphosphate [PI(4,5)P_2_, PIP_2_] accumulates at the host-pathogen interfaces, where elevated PI(4,5)P_2_ levels increase plant susceptibility to fungal infection, whereas depletion of PI(4,5)P_2_ inhibits fungal infection and enhances disease resistance^14,15^. Recently, rice (*Oryza sativa*, *Os*) *CDS1*, also termed *RBL1* (*RESISTANCE TO BLAST1*), was targeted for genome editing to enhance rice resistance to infection by *Magnaporthe oryzae*^16^. The *rbl1* (carrying a loss-of-function mutation resulting in a 19-amino-acid truncation in a conserved active-site motif) and *rbl1*^Δ12^ (carrying a four-amino-acid deletion in the amino-proximal region) plants exhibited broad-spectrum resistance, as the level of the susceptibility factor PIP_2_ is reduced. While the *rbl1* plants exhibited severe growth defects and yield loss due to abolished CDS1 activity, *rbl1*^Δ12^ plants showed normal growth and no reduction in yield. This suggests that the *rbl1*^Δ12^ plants may balance immunity and growth by maintaining moderate levels of PIP_2_ (between those in *rbl1* and WT), while preserving normal levels of other major phospholipids such as PC and PG^16^. The phenotypes of *rbl1*^Δ12^ plants also suggest that *Os*CDS1 mutants with reduced activity are promising candidates for engineering disease-resistant plants. Nevertheless, a more efficient screening method awaits to be established so that more useful mutants can be discovered.

*Arabidopsis thaliana* (*At*) contains six *CDS* genes (*CDS1-CDS6*) that are crucial for plant growth and development^10,17^. CDS1-CDS3 are localized to the ER, whereas CDS4 and CDS5 are plastidial isoforms sharing greater sequence similarity with prokaryotic homologs. The *cds1cds2* double mutant exhibits seedling lethality^11^, and the *cds4cds5* double mutant is non-viable in soil and exhibits sucrose-dependent growth^10^. Both double mutants exhibit defective PG biosynthesis, leading to severe thylakoid structural defects. CDS6 is a mitochondrial homolog of yeast Tam41, and the *Atcds6* mutant is also seedling lethal and deficient in PG and CL synthesis^17^. To date, two mammalian *CDS* isoforms have been identified^18^. Knockdown of human *CDS1* and *CDS2* led to PA accumulation, upregulation of triacylglycerol (TAG) synthesis, and formation of supersized lipid droplets^19^. Recently, low expression of *CDS1* has been observed in various human cancer cell lines, and *CDS2* has emerged as a promising synthetic lethal target for cancer therapy^20,21^. In other species like zebrafish (*Danio rerio*)^22^, *Drosophila*^23^, and *Trypanosoma brucei*^24^, CDS enzymes fulfill vital functions by mediating the PIP_2_ recycling process.

Previously, the crystal structure of *Thermotoga maritima* (*Tm*) CdsA provided initial insights into the overall structure and potential substrate-binding sites of prokaryotic CDS homologs^25^. Nevertheless, the precise catalytic mechanism of CDS enzymes has remained elusive due to the lack of substrate- or product-bound structures. Moreover, eukaryotic CDS1 homologs exhibit marked differences from prokaryotic CdsA, including several additional motifs/domains and natural variations of key catalytic residues^4^. Furthermore, capturing transient intermediate states of the catalytic reaction is highly challenging because of their short lifetimes and subtle conformational changes. To overcome the challenge, time-resolved X-ray crystallography has been successfully applied in capturing the transient reaction intermediates^26–28^, whereas the time-resolved cryo-EM (cryo-TREM) method was primarily applied to trace large-scale conformational changes^29–33^. Recently, the catalytic cycle of the membrane-embedded enzyme GtrB was elucidated through cryo-TREM using a photocaged substrate^34^. Yet the structural dynamics of the CDS enzymes during the CDP-DAG biosynthesis process remain enigmatic and await to be investigated further.

Here, we report the cryo-EM structures of *Os*CDS1 representing five different states in the catalytic process, namely a single-substrate (dioleoyl PA/DOPA)-bound state, two different transitional states containing both substrates (DOPA and CTP) in the active site, a dual-product (CDP-DAG and PPi) -bound state, and a single-product (CDP-DAG)-bound state. Together, these five snapshots represent a sequential series of catalytic intermediate states with distinct conformations, revealing the molecular basis underlying the catalytic cycle of plant CDS. Furthermore, the detailed structural and biochemical analysis results yield unprecedented insights beneficial for future precise engineering of disease-resistant rice varieties through site-directed mutagenesis.

## Results

### Enzymatic activity of *Os*CDS1

To analyze the enzyme kinetics of *Os*CDS1 and discover low-activity mutants for engineering of disease-resistant plants, we established a biochemical assay system by optimizing a previous protocol for *Tm*CdsA^25^. The *V*_max_ of *Os*CDS1 was estimated to be ∼0.3 μmol min^-1^mg^-1^, which is lower than that of *Tm*CdsA (Extended Data Fig. 1a, b and Supplementary Table 1). The [CTP] and [DOPA]-dependent kinetic data were fitted with the Hill equation, yielding *K*_half_ values of 0.07 ±0.01 mM for CTP and 2.36 ±0.45 mM for DOPA. In comparison, *Tm*CdsA exhibits a substantially higher *K*_half_ value (1.82 ±0.19 mM) for CTP but lower *K*_half_ value (0.22 ±0.07 mM) for DOPA. The Hill coefficient of *Os*CDS1 for the [DOPA]-dependent kinetics is 1.3 ±0.2, close to that of *Tm*CdsA (1.2 ±0.4). In contrast, the Hill coefficient of *Os*CDS1 for the [CTP]-dependent kinetics is 0.88 ±0.14, lower than that (1.7 ±0.2) of *Tm*CdsA for CTP (Supplementary Table 1). The results indicate that the kinetic parameters of *Os*CDS1 are fairly different from those of *Tm*CdsA, and it exhibits minimal or no cooperativity for either CTP or DOPA.

### Overall structure of *Os*CDS1

To identify the substrate and product lipid-binding sites in *Os*CDS1, the purified protein was incubated with DOPA or CDP-DAG and exchanged from detergent (glyco-diosgenin/GDN) into amphipol (PMAL-C8) so that the lipids became trapped in the active site (Extended Data Fig. 1c). The cryo-EM maps of *Os*CDS1–DOPA and *Os*CDS1–CDP-DAG complexes were obtained and refined to 3.09 Å and 2.61 Å respectively with *C*2 symmetry applied (Extended Data Fig. 2, 3 and Supplementary Table 2). The bulk transmembrane domain (TMD) hosting the active site cavity is well resolved in both maps, while a small segment of the N-terminal region (1-37) is not observed, presumably due to flexibility. Notably, the map refined in *C*1 symmetry shows the C-terminal domains (CTDs, residues 388–425) hanging below the TMD, and the CTDs do not follow the *C*2 symmetry of the transmembrane domains from two adjacent monomers (Extended Data Fig. 3f). The CTD is also highly flexible and exhibits dramatic conformational changes relative to the transmembrane domain (Supplementary Video 1).

*Os*CDS1 forms a homodimer with overall dimensions of 101 Å (length) ×58 Å (width) ×75 Å (height) (Fig. 1a-d). Each monomer comprises a TMD containing nine membrane-spanning helices (TM1–9), four cytoplasmic loops (CL1–4), four lumenal loops (LL1–4), and a soluble CTD with two short α-helices extending into the lumen (Extended Data Fig. 4a, b). While the TMD of *Os*CDS1 closely resembles that of *Tm*CdsA (PDB: 4Q2E; Cα RMSD of 1.293 Å), TM3 and TM4 exhibit marked structural shifts (Extended Data Fig. 4c). The active-site cavity in the TMD hosts two Mg^2+^ ions at the bottom (designated Mg1 and Mg2, Extended Data Fig. 5) and a conserved aspartate residue (Asp366) serves as a bidentate bridge for coordinating both Mg^2+^ ions simultaneously.

**Figure 1.**
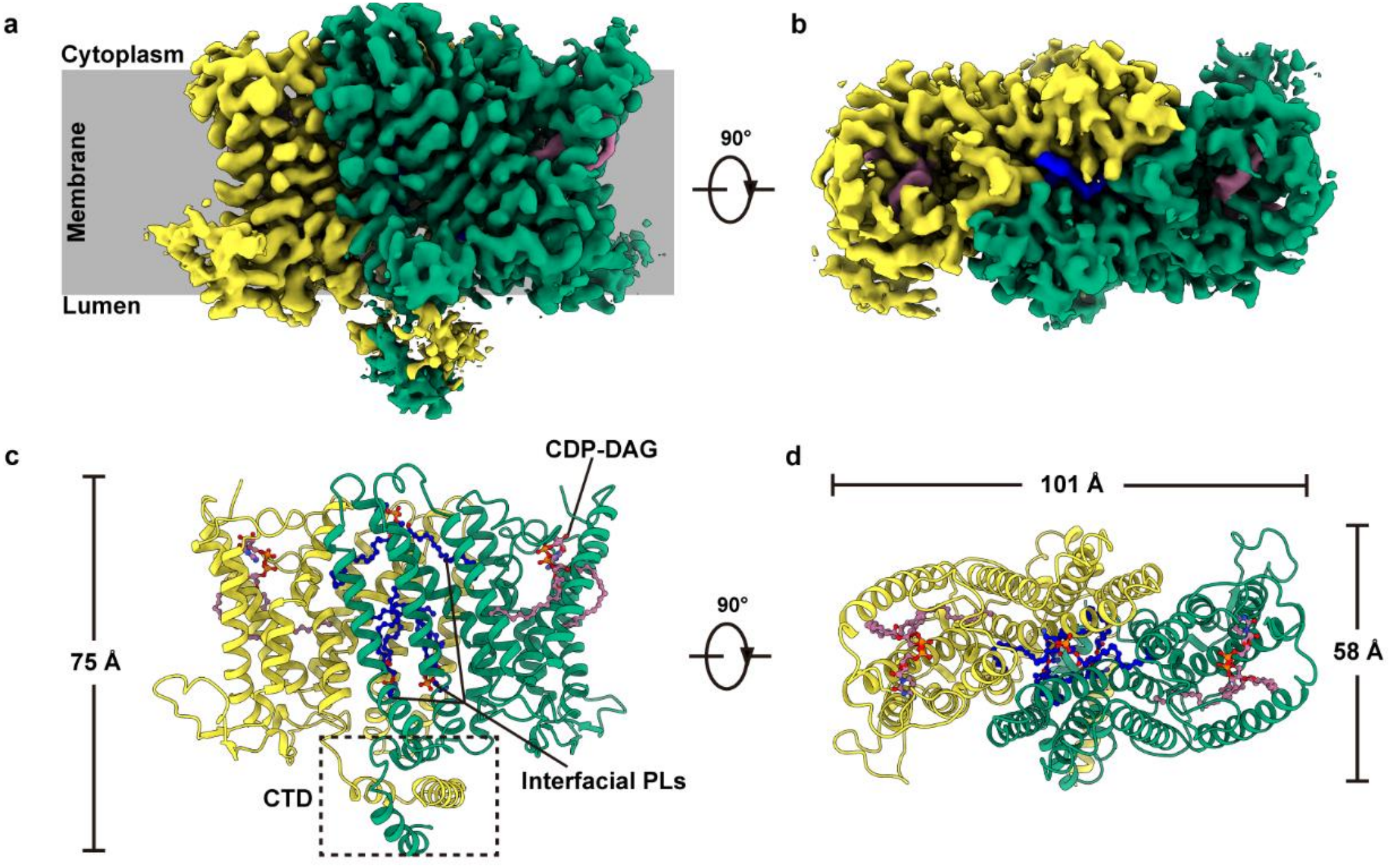
Cryo-EM structure of *Os*CDS1 in complex with CDP-DAG. **a** and **b**, Cryo-EM map of *Os*CDS1–CDP-DAG viewed along the endoplasmic reticulum (ER) membrane plane and normal (from the cytoplasm) respectively. The densities of the two monomers are colored in yellow and green respectively. CDP-DAG is colored in pink and the lipid molecules at the dimer interface are colored in blue. **c** and **d**, Structure of the *Os*CDS1–CDP-DAG dimer viewed along the ER membrane plane and normal (from the cytoplasm). The two monomers are shown as cartoon models and the lipids are presented as ball-and-stick or stick models with the same color codes as those in **a** and **b**. PL, phospholipid.

The dimerization interface of *Os*CDS1 differs substantially from that of *Tm*CdsA. In the *Os*CDS1 dimer, TM3–5, TM8–9, and the CTD are located at the dimerization interface, whereas the *Tm*CdsA dimer interface involves TM4–5 and TM8–9 (Extended Data Fig. 6a, b). Notably, three lipid-like densities are found at the interface between the transmembrane domains of two adjacent *Os*CDS1 monomers. They are modeled as phosphatidylethanolamine (PE) molecules based on the density features and the high abundance of PE in ER membrane (Fig. 1b-d and Extended Data Fig. 6c). On the cytoplasmic side, one interfacial PE molecule bridges adjacent monomers by inserting its fatty acyl chains into their respective TM5-TM8 clefts, with both tail ends contacting the Asp366-Val370 segment of TM9 (Extended Data Fig. 6d). On the lumenal side, a cavity at the dimeric interface accommodates two *C*2-symmetry-related PE molecules enclosed by TM3–5 and TM9 from both monomers. Each PE bridges TM3, TM5, and TM9 from one monomer with TM3’ and TM4’ of the other. In comparison, *Tm*CdsA has a tightly packed dimerization interface lacking space for lipid molecules (Extended Data Fig. 6b, d). In *Os*CDS1, multiple aromatic residues (Phe113, Phe120, Phe163, Trp184, and others), conserved in eukaryotic homologs but not in prokaryotic ones, are located at the dimer interface and form van der Waals interactions with the PE molecules (Extended Data Fig. 6e and Supplementary Fig. 1). The eukaryote-specific residues in *Os*CDS1 likely enable interfacial lipid binding and cause the structural shifts of TM3 and TM4 relative to those of *Tm*CdsA (Extended Data Fig. 4c). Moreover, the CTDs from two adjacent *Os*CDS1 monomers intertwine with each other and contribute to the dimerization of *Os*CDS1 (Fig. 1c). It accounts for 33.3% (1158.3 Å^2^) of the total buried surface area (3477.8 Å^2^) in the *Os*CDS1 dimer. Accordingly, the TMD, interfacial lipids, and CTD collectively mediate dimerization of *Os*CDS1 (Supplementary Table 3).

The CTD is conserved across various eukaryotic CDS1 homologs, but absent in *Tm*CdsA and other prokaryotic homologs (Supplementary Fig. 1). To further investigate the function of CTD in *Os*CDS1, we generated four C-terminal truncation mutants (CΔ10, CΔ20, CΔ30, and CΔ38). All four mutants exhibited drastically reduced enzymatic activities at 3-6% of the WT levels (Extended Data Fig. 7a, b). As the CTD is directly connected with the active site-lining TM9 and several key catalytic residues, such as Asp366 and Asp363, are located on TM9 (Supplementary Table 4)^25^, the truncation of the CTD possibly destabilizes TM9 and perturbs the active site region (Extended Data Fig. 7c). Therefore, the CTD not only participates in dimerization but may also regulate the catalytic function of *Os*CDS1 by modulating the spatial position and/or orientation of TM9.

LL4 is an extended long loop between TM7 and TM8, residing near the lumenal surface of the ER membrane. It comprises two short anti-parallel β-sheets (residues 295–297 and 312–314) and a flexible loop (residues 298–311) (Extended Data Fig. 4a-b and 7d; Supplementary Fig. 1). Structurally, LL4 forms a cushion beneath the funnel-shaped active-site cavity of *Os*CDS1, closely interacting with the lumenal parts of TM1-TM2 and TM5-TM6 to stabilize these active site-lining transmembrane helices (Extended Data Fig. 7e). To dissect its function, we generated a series of LL4 truncation mutants (Extended Data Fig. 7f). Truncating a short loop between the two β-sheets (ΔLL4-1, Δ301–311) only slightly reduced its activity. However, larger deletions (ΔLL4-2 and ΔLL4-3) completely abolished the enzymatic activity, indicating that removal of the 294–314 or 274–311 region in LL4 may have a dramatic impact on the active site (Extended Data Fig. 7f, g). Notably, the ΔLL4-3 mutant has a shortened TM7–TM8 loop comparable to that of *Tm*CdsA (Extended Data Fig. 7f, h), but the activity is still greatly reduced. Hence, *Os*CDS1 relies on the extended LL4 region to stabilize the active site.

### DOPA- and CDP-DAG-binding regions in the active site

The computational docking results for *Tm*CdsA suggested that DOPA is likely accommodated in a deep amphipathic cavity enclosed by TM1, TM6, and the TM8-TM9 region, while CTP may bind at a shallow, concave, hydrophilic groove near the TM6-TM7 loop region^25^. In the *Os*CDS1–DOPA structure, DOPA does occupy the predicted cavity, but its headgroup and acyl chain orientations differ from the previous model. Specifically, one fatty acyl chain (likely *sn*-1) inserts into a tubular cleft between TM1-TM2 and TM5-TM6 (Fig. 2a, Extended Data Fig. 8a), rather than between TM1 and TM2 as modeled in *Tm*CdsA^25^. The other is located between TM1 and TM6, and extends along the micelle (or lipid bilayer)-covered hydrophobic surface, displaying weaker density due to high flexibility (Fig. 2a and Extended Data Fig. 8b). The B-factors for TM1 and TM6 are substantially higher than those of the other seven TM helices, suggesting they are also very flexible (Extended Data Fig. 8b). Hence, TM1 and TM6 form a narrow hydrophobic lateral gate potentially opening wider to allow DOPA to diffuse into the active site from the lipid bilayer.

**Figure 2.**
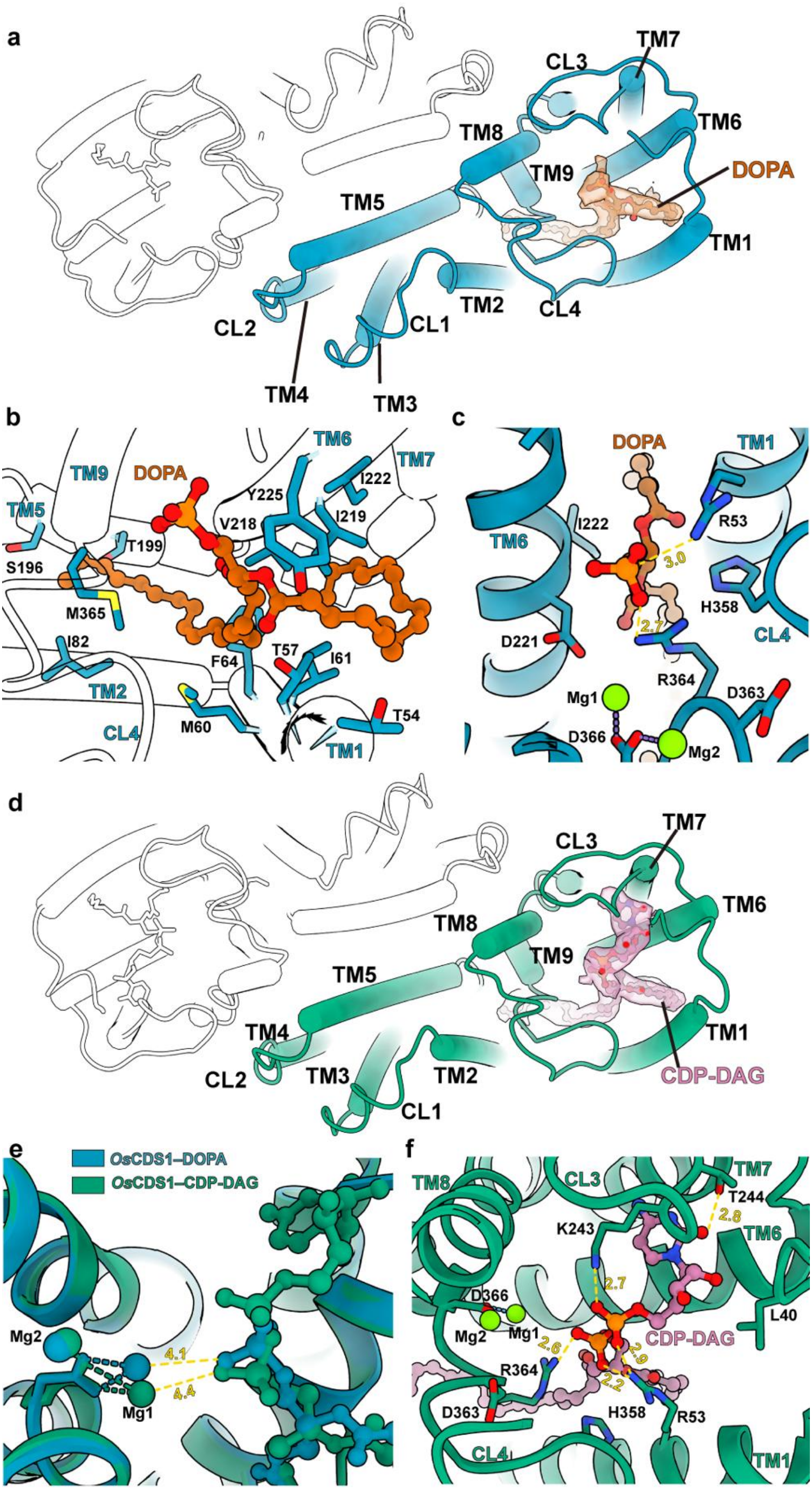
The DOPA- and CDP-DAG-binding sites in *Os*CDS1. **a**, Structure of the *Os*CDS1–DOPA complex. The view is from the cytoplasm. **b**, The hydrophobic interactions between the amino acid residues in *Os*CDS1 and the fatty acyl chains of DOPA. **c**, The binding site of the polar head group of DOPA. In **a-c**, DOPA is shown as the ball-and-stick model. **d**, Structure of the *Os*CDS1–CDP-DAG complex viewed from the cytoplasm. **e**, The change of distances between Mg1 and DOPA/CDP-DAG. **f**, The binding site of the CDP-DAG head group. In **d-f**, CDP-DAG is shown as ball-and-stick model. In **a** and **d**, the cryo-EM densities of DOPA and CDP-DAG are presented as transparent surfaces superposed on the ball-and-stick models. The unit for the numbers labeled nearby the dash lines in **c**, **e**, and **f** is Å.

The fatty acyl chains of DOPA form extensive hydrophobic interactions and van der Waals contacts with *Os*CDS1. Specifically, the *sn*-1 acyl chain is stabilized by Met60, Ile61, Phe64, Ile82, etc., while the *sn*-2 acyl chain interacts with Thr54, Thr57, Ile219, Ile222, and Tyr225 (Fig. 2b and Extended Data Fig. 8c). Notably, there might be a π-π interaction between the double bond of the *sn*-1 acyl chain and Phe64 (Extended Data Fig. 8c). Phe64 is conserved in many other species (Supplementary Fig. 1), and likely contributes to selective binding of unsaturated phosphatidic acids, consistent with previous studies on *Arabidopsis thaliana* and *E. coli* CDS homologs^11,35^. The glycerol backbone of DOPA is clamped by His358 from CL4 and the Asp221-Ile222 segment of TM6 (Fig. 2c). Meanwhile, its phosphate head group forms salt bridges with Arg53 from TM1 and Arg364 from TM9 (Fig. 2c). These ionic interactions stabilize the phosphate group at a position near Mg1 for activation before reacting with the α-phosphate of CTP.

In the *Os*CDS1−CDP-DAG complex, the phosphatidyl group of CDP-DAG binds at a position very similar to that of DOPA (Fig. 2d), except that its β-phosphate is slightly farther (by 0.3 Å) from Mg1 than the phosphate group of DOPA (Fig. 2e). While Arg53 and Arg364 maintain the salt bridges with the β-phosphate, Arg53 forms an additional ionic interaction with the α-phosphate of CDP-DAG (Fig. 2f and Extended Data Fig. 8d). The CMP group intercalates in a cytoplasmic groove surrounded by CL3, TM6, and TM7. It is stabilized by a salt bridge between the α-phosphate and Lys243, a hydrogen bond between Thr244 and the cytosine carbonyl, and an extensive water-mediated network (Fig. 2f and Extended Data Fig. 8d, e). Moreover, an N-terminal segment (Leu39-Asn45) of *Os*CDS1 encloses the active-site cavity from one side, where Leu40 contacts the ribose ring directly and via an interstitial water molecule (Fig. 2f and Extended Data Fig. 8f).

### Capturing the transitional states of the dynamic catalytic process

CDS enzymes follow a sequential reaction mechanism requiring co-occupancy of CTP and PA in the active site for catalysis^35–37^. To capture the short-lived, transient intermediates between the initial DOPA-bound and later CDP-DAG-bound states, we performed an on-grid CTP-triggered reaction by using the *Os*CDS1–DOPA complex in PMAL-C8. The amphipol tightly encloses the TMD, preventing DOPA from diffusing into the solution. To initiate the reaction, the *Os*CDS1–DOPA complex was supplied with CTP right after the sample was applied onto the grid and the reaction was allowed to proceed for seven seconds before plunge-freezing in liquid ethane (Fig. 3a). The result of temporal kinetics confirm that the complex remains active in PMAL-C8, and the sampling time point falls well within the rapid burst phase of CDP-DAG synthesis, yielding a mixture of various transitional states (Extended Data Fig. 1d).

**Figure 3.**
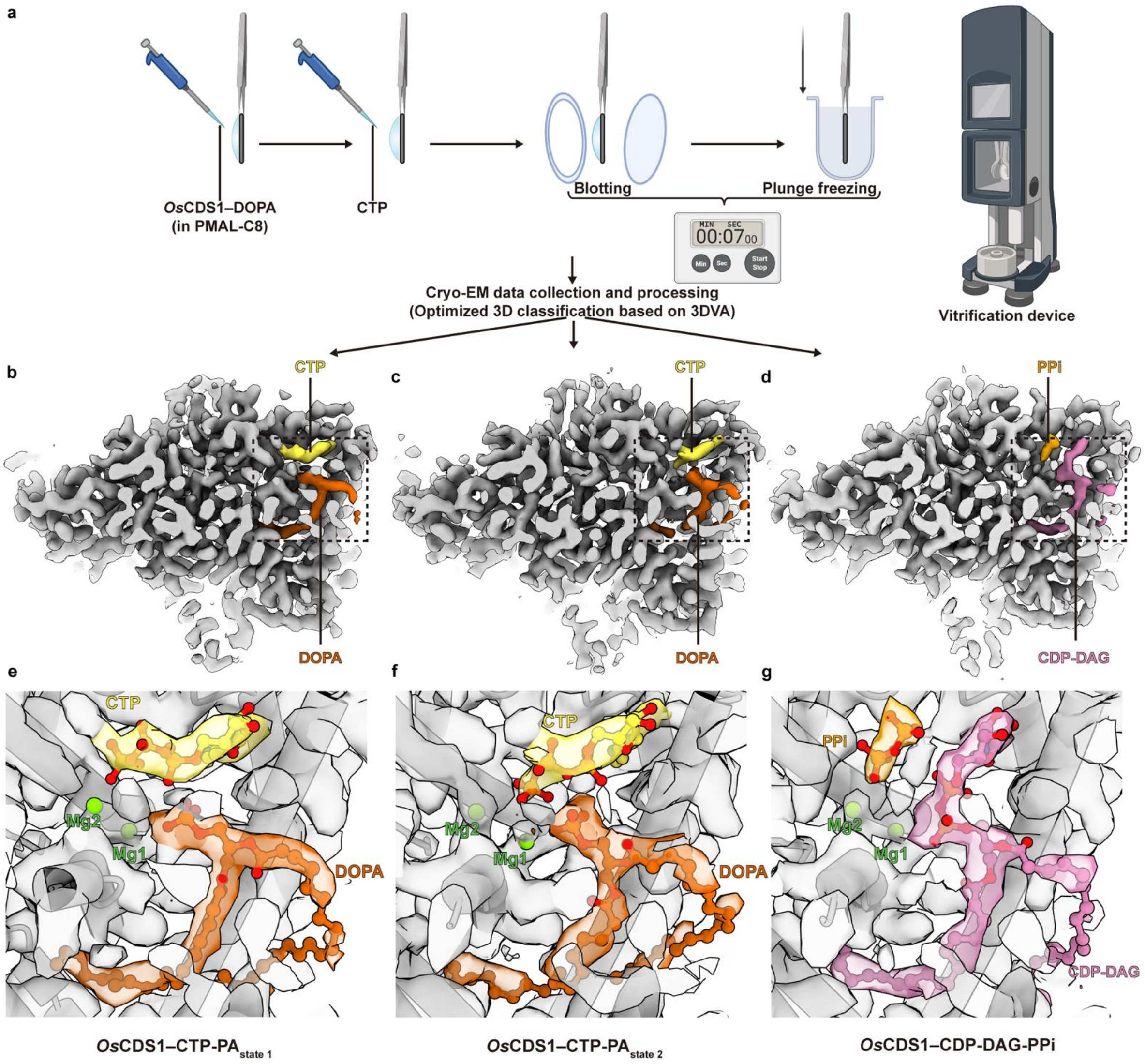
A carefully controlled real-time on-grid reaction catalyzed by *Os*CDS1. **a**, An overall scheme of the cryo-EM sample preparation for the sample generated through the on-grid reaction triggered by CTP. **b-d**, The cryo-EM maps of *Os*CDS1–CTP-PA_state 1_ (**b**), *Os*CDS1–CTP-PA_state 2_ (**c**), and *Os*CDS1–CDP-DAG-PPi (**d**) obtained through an optimized 3D classification procedure based on the 3DVA analysis method. The densities of CTP, DOPA, PPi, and CDP-DAG are colored in yellow, burnt orange, orange and pink, respectively. **e**, **f**, and **g**, The zoom-in view of the active site regions of *Os*CDS1 corresponding to the dash boxed area shown in **b**, **c**, and **d**, respectively. Contour levels in **b** and **e** were set to 0.07, in **c** and **f** to 0.08, and in **d** and **g** to 0.08 using ChimeraX.

To resolve the different transitional states of *Os*CDS1 in the dynamic catalytic process, we have collected a large cryo-EM dataset and implemented a 3D variability analysis (3DVA) data-processing scheme to separate the enzyme-substrate/product complexes at different states (Extended Data Fig. 9a-e). The approach yielded 20 continuous frames exhibiting a normal distribution of overlapping particles (Extended Data Fig. 9d). As the particle number per frame was limited and 3DVA was performed on the entire protein, we utilized the simple output mode to monitor density variations in the chamber (Supplementary Video 2) and the intermediate mode to merge adjacent similar frames for further classification of particles with different conformational states. After iterative cycles of refinement, we have successfully resolved two different dual-substrate (CTP and DOPA)-bound states designated *Os*CDS1−CTP-PA state 1 (3.24 Å) and state 2 (3.16 Å), and one dual-product (CDP-DAG and PPi)-bound state, namely *Os*CDS1−CDP-DAG-PPi (3.18 Å) (Fig. 3b-g, Extended Data Fig. 9 and Supplementary Table 2).

### The CTP-binding site and conformational changes induced by CTP

The CTP density is well-defined in the structures of *Os*CDS1−CTP-PA_state 1_ (Fig. 3b, e) and *Os*CDS1−CTP-PA_state 2_ (Fig. 3c, f). The cytidine group of CTP binds in a cytoplasmic groove near the CL3 region (Fig. 4a, b), like the head group of CDP-DAG (Extended Data Fig. 8d and 10a). Meanwhile, the triphosphate group of CTP has the α-phosphate positioned near the phosphate group of DOPA, the β-phosphate bent toward Lys242 at the cytoplasmic surface, and the γ-phosphate forming an ionic interaction with Mg2 and Lys343 in *Os*CDS1−CTP-PA_state 1_ (Fig. 4a and Extended Data Fig. 10a). Relative to state 1, CTP in *Os*CDS1−CTP-PA_state 2_ shifts slightly closer to the di-metal center, while its triphosphate group changes to a less bent conformation with the P_α_-P_β_-P_γ_ angle expanding from 86.1° to 109.1° (Fig. 4b and Extended Data Fig. 10b). The γ-phosphate group moves to a position between Mg2 and Mg1, farther from Lys343 but closer to Mg1 and Lys243 relative to the corresponding group in state 1. The γ-phosphate may form ionic interactions with Mg1, Mg2, and Lys243, while the α-phosphate moves closer toward Arg53 to form an ionic interaction (Fig. 4b and Extended Data Fig. 10b, c).

**Figure 4.**
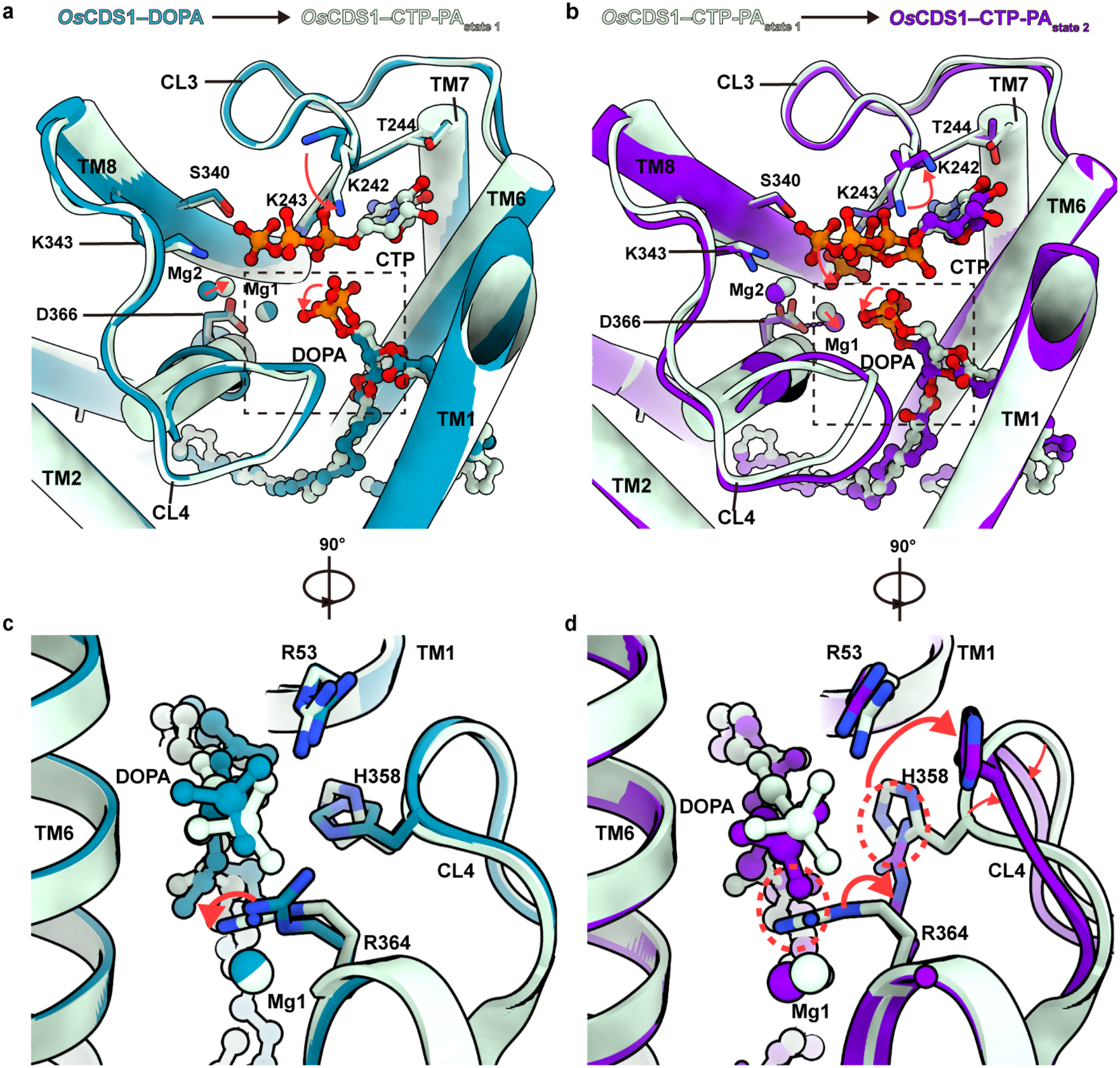
A pair-wise superposition and comparative analysis of the active sites from *Os*CDS1–DOPA, *Os*CDS1–CTP-PA_state 1_, and *Os*CDS1–CTP-PA_state 2_. **a** and **c**, Superposition of the active sites from *Os*CDS1–DOPA and *Os*CDS1–CTP-PA_state 1_. The red arrows indicate the putative transitions from *Os*CDS1–DOPA to *Os*CDS1–CTP-PA_state 1_. **b** and **d**, Superposition of the active sites from *Os*CDS1–CTP-PA_state 1_ and *Os*CDS1–CTP-PA_state 2_. The red arrows indicate the putative transitions from *Os*CDS1–CTP-PA_state 1_ to *Os*CDS1–CTP-PA_state 2_. The red dash ellipses indicate the local regions with potential steric hindrance induced by the movements of the DOPA head group and Arg364.

Evidently, CTP binding triggers conformational changes of nearby amino acid residues in the active site (Fig. 4a-d). When CTP binding, Lys242 shifts slightly closer to the β-phosphate group, while the DOPA headgroup moves 0.9 Å toward Mg1 and Arg364 to avoid steric hindrance with the α-phosphate of CTP (Fig. 4a, c). Progressing from the state 1 to state 2, the DOPA headgroup migrates further towards Mg1. Thus, the closest distance between DOPA headgroup and Mg1 gradually decreases from 4.1 to 3.8 and 3.2 Å (Fig. 4a-b and Extended Data Fig. 10d-f). The close Mg1-DOPA interaction likely lowers the p*K*_a_ value of the DOPA phosphate via the electron-withdrawing effect of the Mg^2+^ ion. Concurrently, the movement of DOPA also induces conformational changes in the nearby Arg364 residue (Fig. 4c, d and Extended Data Fig. 10g-i). In state 2, Arg364 switches from a bent conformation to an extended one and occupies the original position of His358. Concomitantly, the inward buried His358, originally located near the glycerol backbone of DOPA, is pushed by Arg364 to an outward exposed orientation facing the α-phosphate of CTP, along with a local rearrangement of CL4 (Fig. 4b, d and Extended Data Fig. 10h-i). Collectively, these results indicate that subtle and evident gradual transitions occur in the active site of *Os*CDS1 to have CTP and DOPA aligned properly, poising the DOPA phosphate for further nucleophilic attack on the α-phosphate of CTP.

### Conformational transition from the substrate- to product-bound states

While *Os*CDS1–CTP-PA_state 2_ is likely at a reaction-ready state, the dual-product-bound *Os*CDS1−CDP-DAG-PPi complex represents the post-reaction state. Such transitional substrate- and product-bound states are rarely captured simultaneously in integral membrane enzymes, providing a rare opportunity to analyze the conformational changes of *Os*CDS1 before and after product formation (Fig. 5a, c and d). In the *Os*CDS1−CTP-PA_state 2_ structure, a water molecule is located near the DOPA phosphate, the β-phosphate of CTP, and His358 (Fig. 5c). His358 likely serves as a general base to deprotonate the phosphate group of DOPA, while the water molecule may mediate proton transfer to the leaving β-phosphate of CTP. The closest distance between the DOPA phosphate and the α-phosphate of CTP is 3.1-4.0 Å. A further slight rearrangement of the reactive groups will potentially enable the DOPA phosphate O^-^ to initiate a nucleophilic attack on the P_α_ atom of CTP.

**Figure 5.**
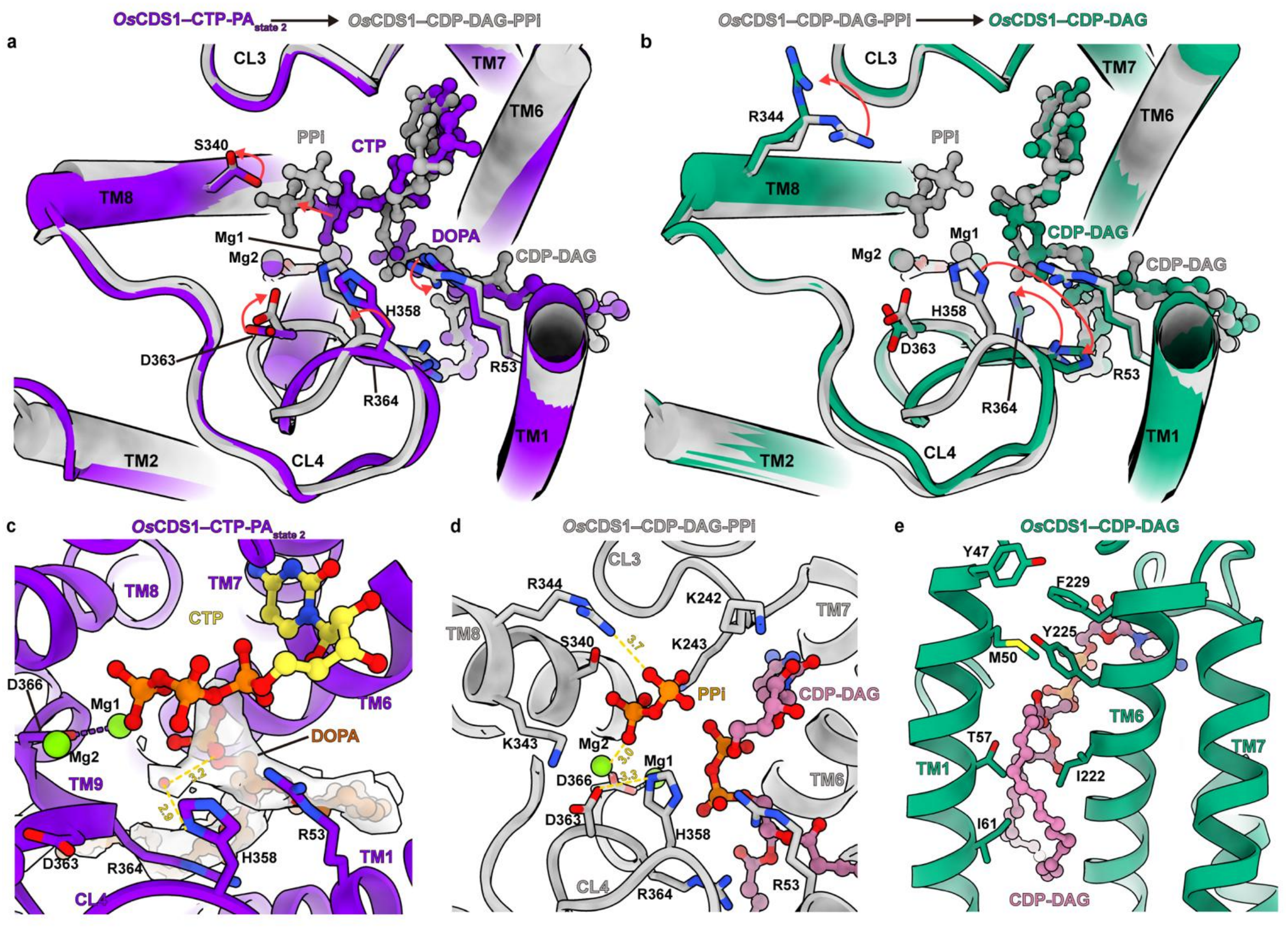
A detailed comparison and analysis on the active sites of *Os*CDS1–CTP-PA_state 2_, *Os*CDS1–CDP-DAG-PPi, and *Os*CDS1–CDP-DAG. **a**, Superposition of the active sites from *Os*CDS1–CTP-PA_state 2_ and *Os*CDS1–CDP-DAG-PPi. The red arrows indicate the putative transitions from *Os*CDS1–CTP-PA_state 2_ to *Os*CDS1–CDP-DAG-PPi. **b**, Superposition of the active sites from *Os*CDS1–CDP-DAG-PPi and *Os*CDS1–CDP-DAG. The red arrows indicate the potential transitions from *Os*CDS1–CDP-DAG-PPi to *Os*CDS1–CDP-DAG. **c** and **d**, Zoom-in views of the active sites of *Os*CDS1–CTP-PA_state 2_ and *Os*CDS1–CDP-DAG-PPi, respectively. **e**, A lateral gate between TM1 and TM6 of *Os*CDS1–CDP-DAG. The unit for the numbers labeled nearby the dash lines in **c** and **d** is Å.

In the post-reaction *Os*CDS1–CDP-DAG-PPi structure, His358 shifts by 2.4 Å towards Asp363 and PPi relative to its position in *Os*CDS1-CTP-PA_state 2_. Asp363 may stabilize His358 through a hydrogen bond to facilitate proton transfer (Fig. 5a, c, and d). Additionally, Arg53 undergoes a rotamer switch, increasing its distance from the α-phosphate group of CDP-DAG to 4.0 Å while maintaining the ionic interaction with the β-phosphate (derived from DOPA) (Fig. 5a). Meanwhile, the PPi ion moves outward by 2-3 Å relative to the β- and γ-phosphate groups of CTP, and induces slight rearrangements of nearby amino acid residues (Fig. 5a).

Previous studies have demonstrated that PPi is the first product released (before CDP-DAG) in both yeast CDS1 and *E. coli* CdsA^37,38^. PPi forms a salt bridge with Arg344 on the cytoplasmic surface on one side and interacts with Mg2 on the other (Fig. 5b, d). It is also encircled by Ser340, His358, Lys243, and Arg344 at distances of 3.1-3.8 Å, likely forming hydrogen bonds or ionic interactions (Fig. 5d). Upon PPi release, Arg344 flips away from the PPi-binding site, while Arg364 and His358 revert to conformations like those in *Os*CDS1–DOPA (Fig. 5b). In *Os*CDS1–CDP-DAG-PPi, the newly synthesized CDP-DAG exhibits an overall position and conformation resembling the exogenously loaded CDP-DAG (Fig. 5b). As the lateral gate between TM1 and TM6 is enclosed by Tyr47, Met50, Thr57, and Ile61 from TM1, together with their counterparts (Phe229, Tyr225, Ile222, and Val218) on TM6, subsequent release of CDP-DAG into the lipid bilayer is likely facilitated by further movement of TM1 and TM6 to open the gate (Fig. 5e).

### Structure-guided rational design of low-activity mutants

The *rbl1*^Δ12^ plants grow normally and maintain an intermediate level of PI(4,5)P_2_ between WT and *rbl1* plants, implying that the *rbl1^Δ12^* plants may have partial CDS activity to sustain PIP_2_ biosynthesis and plant growth^16^. The rbl1^Δ12^ mutant has only four amino acid residues (Ile75-Ala77 and Val79) deleted from the amino-proximal region of *Os*CDS1, whereas the rbl1 mutant has 19 amino acid residues (Asp350-Gln368) truncated in the conserved active-site region. Our enzymatic activity assay results indicate that the rbl1 protein is completely inactive as expected, and curiously, no activity could be detected for the rbl1^Δ12^ protein either (Supplementary Fig. 2a, b). To gain structural insights, a structural model of rbl1^Δ12^ was generated through AlphaFold 3 (ref. ^39^) and compared with the *Os*CDS1−CDP-DAG structure (Supplementary Fig. 2a). In the predicted structure of rbl1^Δ12^, the absence of four residues on TM2 causes an axial shift of TM2 by approximately one α-helix turn and TM1 is pivoted by ∼ 8° toward the central membrane plane relative to WT *Os*CDS1. Because TM1 is involved in binding DOPA/CDP-DAG and forming the lateral gate, the structural changes caused by the mutation in rbl1^Δ12^ may affect the active site, causing the dramatic loss of activity.

To further identify low-activity *Os*CDS1 variants for future engineering of disease-resistant lines, we generated a series of site-directed mutants by targeting the amino acid residues around the substrate molecules (Fig. 6a, b) or the Mg^2+^-binding sites (Fig. 6c). The result indicates that the S340A, R53K, R344K, K242A, D366N, and D366E mutants exhibit partial activity, making them potentially useful for engineering the disease-resistant rice (Fig. 6a-c). Among them, the K242A mutant corresponds to the R166A mutant of *Tm*CdsA (approximately 70% activity of the WT) and retains 83.7% activity of the WT *Os*CDS1 (Fig. 6b and Supplementary Table 4). In comparison, the R53A, R364A, H358A, T244A, R364K, D363N, and D363E mutations nearly abolish enzymatic activity, confirming their essential roles in catalysis (Fig. 6a-c). Taken together, the above partial-activity mutants may be suitable candidates for further *in vivo* test to generate the disease-resistant plants for agricultural uses.

**Figure 6.**
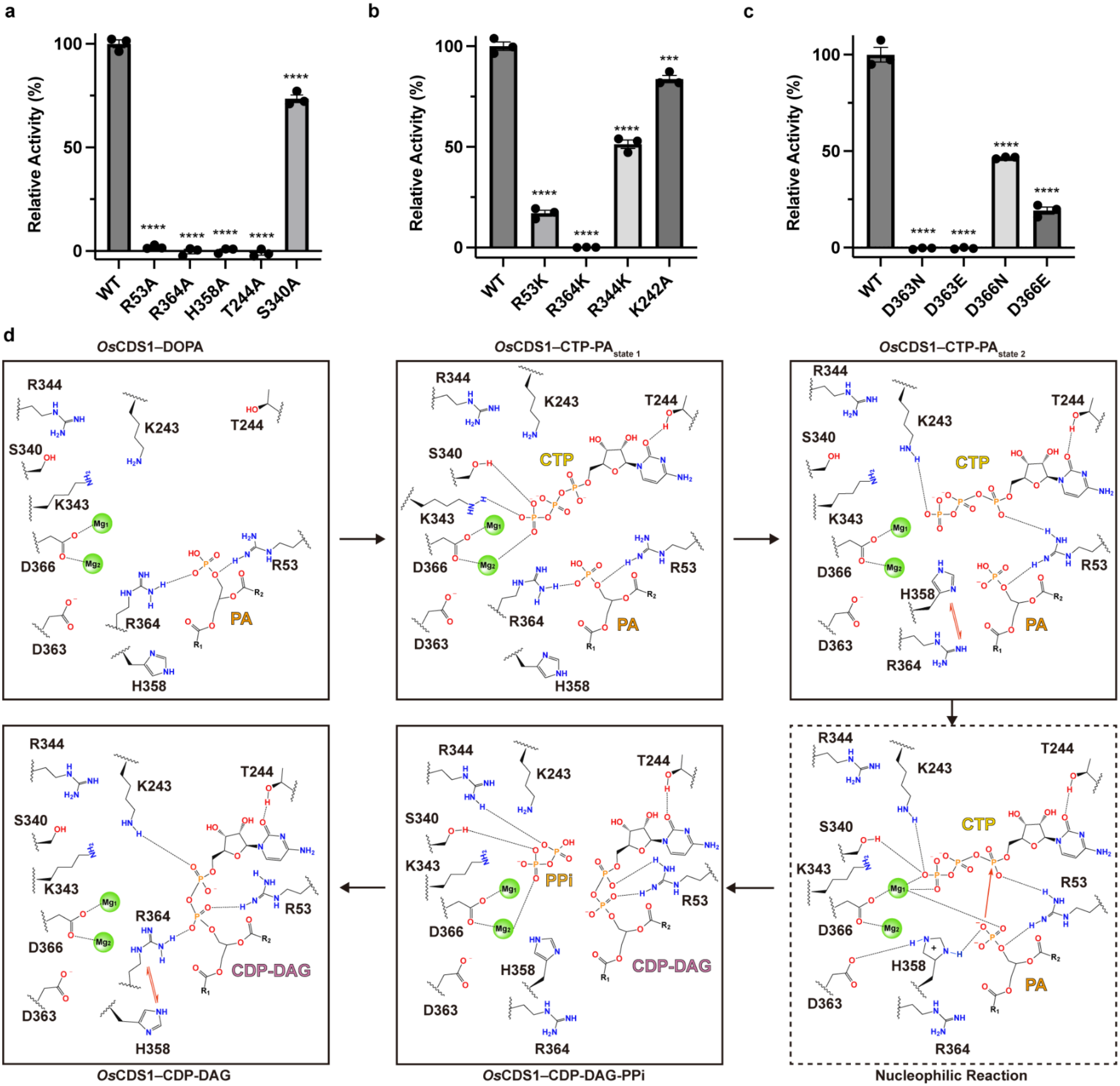
The enzymatic activities of various mutants of *Os*CDS1 and a proposed model accounting for the catalytic mechanism. **a** and **b**, The relative activities of the *Os*CDS1 variants with site-directed mutations on the key residues around the substrates. The activity of wild-type enzyme (WT) is normalized to 100%. **c**, The effects of mutations on the conserved aspartate residues involved in binding the central Mg^2+^ ions at the active site of *Os*CDS1. The error bars in **a-c** represent the standard error of the mean (s.e.m., n = 3). The statistical analysis was carried out by comparing the data of mutants with the WT using an ordinary one-way ANOVA with Dunnett’s multiple comparisons test. ***, P<0.001, **** represents P<0.0001. **d**, A proposed model for the catalytic mechanism of *Os*CDS1. The two central Mg^2+^ ions (Mg1 and Mg2) are presented as green spheres and the key amino acid residues at active site region are shown as stick models. The dash lines indicate non-covalent interactions (hydrogen bonds, coordination bonds or ionic interactions) between two adjacent groups. The single red arrow indicates the nucleophilic attack launched by the phosphate group of PA, while the double half arrows denote the switch between Arg364 and His358.

## Discussion

Basing on our structural and biochemical analysis, we hereby propose a detailed model to account for the catalytic mechanism of *Os*CDS1 (Fig. 6a-d and Supplementary Table 4). Initially, DOPA may enter the active site through the lateral gate between TM1 and TM6. Its phosphate group is stabilized by Arg53 and Arg364, both of which are essential for enzymatic activity (Fig. 6a, b). CTP preliminarily binds to the CL3-TM6-TM7 cytoplasmic pocket, where its cytosine is stabilized by Thr244 and the γ-phosphate binds to Ser340, Lys343, and Mg^2+^ (Mg2). The nearly abolished activity of the T244A mutant indicates the crucial role of Thr244 in binding CTP for the catalytic reaction (Fig. 6a). Arg53 and Lys243 may further induce conformational changes in the triphosphate group of CTP, driving its γ-phosphate toward Mg1 and PA head group. Consistent with this, Lys243 is highly conserved among prokaryotic (corresponding to Lys167 in *Tm*CdsA) and eukaryotic CDS homologs (Supplementary Fig. 1 and Supplementary Table 4). Concurrently, CTP binding and its rearrangement push the head group of DOPA closer to Mg1, thereby lowering its p*K*_a_ value for further reaction with the α-phosphate of CTP. Such displacement of DOPA further triggers a conformational transition of Arg364 from a bent to an extended state. Consequently, the extended Arg364 occupies the original position of His358, forcing His358 to flip from an inward position to an outward one near the β-phosphate of CTP (Supplementary Video 3).

While a previous biochemical study suggested that CTP may bind to CDS first^37^, our results demonstrate that the enzyme can also catalyze the reaction when PA binds before CTP (Fig. 3 and Extended Data Fig. 1d). The reaction catalyzed by CDS is most likely compatible with either order of substrate binding. If CTP binds to the active site before PA, it may occupy an initial site resembling the one in *Os*CDS1–CTP-PA_state 1_ and its polyphosphate group is likely flexible due to lack of restraints, until PA binding induces it to change to a reaction-ready state like *Os*CDS1–CTP-PA_state 2_.

The catalytic process likely encompasses multiple rate-limiting steps, so that two different substrate-bound and one product-bound states can be captured in one cryo-EM sample. The structural comparison between *Os*CDS1–CTP-PA_state 2_ and *Os*CDS1–CDP-DAG-PPi, along with the biochemical assay results (Fig. 6a, c, d), suggests that the catalysis may proceed through the following coordinated steps. Firstly, His358 deprotonates the phosphate group of PA with the assistance of Asp363. Secondly, Mg1 coordinates with both PA and the γ-phosphate of CTP simultaneously to align the phosphate of PA with the α-phosphate of CTP for further reaction. Thirdly, the deprotonated PA executes a nucleophilic attack on the α-phosphate of CTP to form a new phosphodiester bond. Finally, Mg2 facilitates the break of the PPi leaving group from the newly synthesized CDP-DAG (Fig. 6d).

As CDS enzymes belong to the nucleotidyltransferase superfamily, the two-metal-ion mechanism may serve as a relevant model as previously demonstrated for DNA/RNA polymerases^40,41^. It was proposed that Mg1 and Mg2 exert catalytic roles and that there might be a transient penta-covalent intermediate with the two substrate molecules linked covalently during the catalytic process. Given its short lifetime and low abundance, the pentavalent intermediate was not resolved in our cryo-EM data. Besides the canonical two-metal-ion mechanism, the conserved His358 observed in *Os*CDS1 may act as a general base in the catalytic process, a strategy reminiscent of several other phospholipid transferases^42–45^.

Basing on the structural, biochemical and sequence alignment results, we hereby defined a universally conserved catalytic motif for the CDS enzymes, namely PGHGGxxD_1_RxD_2_ (Supplementary Fig. 1). During catalysis, the dynamic switch of the H-R pair (His358-Arg364 in *Os*CDS1) is likely critical for triggering the reaction. The interaction of the D_1_-H pair (Asp363-His358 in *Os*CDS1) is probably essential for aligning the His residue with the head group of PA and the β-γ-phosphate groups of CTP for subsequent proton transfer. D_2_ (Asp366 in *Os*CDS1) serves as a key residue for coordinating Mg1 and Mg2 which are involved in PA activation and alignment of PA with the α-phosphate of CTP. Notably, the D366N and D366E mutants exhibit partial activity (Fig. 6c). While Asp366 (D_2_) is vital for ion coordination, substituting it with Asn or Glu may affect the coordination environments of Mg^2+^ ions in the active-site center. Such mutations likely impair the binding site of Mg2 (D366N) while preserving the Mg1-binding site, or allows both Mg^2+^ ions to bind at slightly different positions (D366E). Therefore, the two mutants exhibit relatively low but detectable activity.

*Os*CDS1 adopts a dimerization interface distinct from that of *Tm*CdsA (Extended Data Fig. 6), presumably reflecting the adaptive evolution of CDS enzymes in different membrane lipid environments (Supplementary Fig. 1). In the ER membranes of plant cells, three lipid molecules might be recruited to the dimerization interface of CDS, as demonstrated in the *Os*CDS1 structure. Likewise, several other transferases involved in eukaryotic phospholipid biosynthesis, such as choline-phosphotransferases and phosphatidylserine synthases, also contain lipid molecules at their dimerization interface^43–45^. The CTD is also a characteristic feature of eukaryotic CDS enzymes, extending the dimerization interface to the soluble region in the ER lumen. It is absent in prokaryotic CdsA homologs, and has not been observed in other phospholipid transferases either. Truncation of only 10 amino acid residues from the CTD led to a dramatic reduction in enzymatic activity (Extended Data Fig. 7b). Therefore, the CTD is likely a crucial element for regulating the enzyme activity, potentially responding to factor/factors from the ER lumen. Furthermore, the natural active-site variations may account for the lower activity of eukaryotic CDS enzymes relative to prokaryotic CdsA (Supplementary Fig. 1). Nevertheless, the emergence of multiple eukaryotic CDS paralogs (including TAM41/TAMM41) likely compensates for the reduced efficiency, enabling more sophisticated modulation of phospholipid biosynthesis in eukaryotic cells^9–12^.

The *rbl1*^Δ12^ plants contain an intermediate level of PIP_2_ (between the wild-type and *rbl1* plants) for sustaining plant growth^16^, but no enzymatic activity could be detected for either rbl1 or rbl1^Δ12^ proteins (Supplementary Fig. 2b). The loss of activity in rbl1 is consistent with the previous results of membrane lipid composition analysis and PIPs/PIP_2_ content analysis^16^. On the other hand, the abolished activity of rbl1^Δ12^ is an unexpected but remarkable feature opening new directions for future studies. One possibility is that rbl1^Δ12^ may exhibit some residual enzymatic activity in the native ER membrane environments of plant cells, or that there might be some unknown endogenous factors in plant cells crucial for stabilizing the *Os*CDS1 and enhancing its activity at a level higher than that observed for the recombinant protein expressed in the heterologous insect cells, which needs further investigation. Alternatively, the other orthologs of *Os*CDS1 may be upregulated to compensate the reduction of CDS activity in *rbl1*^Δ12^ plants, since there are multiple CDS orthologs in rice (Supplementary Fig. 3).

In this study, we applied a real-time on-grid reaction strategy to capture the intermediate states of an integral membrane enzyme using a carefully controlled cryo-EM sample preparation method guided by enzymatic kinetic analysis. By trapping PA or CDP-DAG in the active site of *Os*CDS1 embedded in the amphipathic polymer PMAL-C8, free diffusion of lipid molecules in and out of the active site was prevented, whereas diffusion of CTP from the aqueous solution into the active site and release of PPi from the active site were most likely unaffected. Thus, the method enables a focused investigation on the catalytic process itself. In addition, the improved 3DVA-based data processing strategy enabled effective classifications and reconstructions of three intermediate states crucial for understanding the dynamic behaviors of *Os*CDS1 during the catalytic process. For future studies, development of high-speed sample preparation techniques such as microfluidics^32^, or the use of photocaged substrates^34,46^, could improve the temporal resolution to the millisecond or even microsecond scale. The application of these methods will enable visualization of more transient intermediate states of the catalytic reaction process.

In summary, our work provides unprecedented insights into the dynamic molecular mechanism underlying the CDP-DAG biosynthesis mediated by CDS (Supplementary Video 3). Moreover, the results establish a solid foundation for future structure-guided engineering of *CDS* to enhance immunity in plants, because CDS plays a critical role in immunity through a manner inversely related to its enzymatic activity as previously demonstrated in rice and *Arabidopsis*^16,47^. In addition, CDS homologs are fairly conserved across diverse plants. Importantly, genome editing technologies in plants are developing rapidly^48^, such as base-editing methods that can introduce specific nucleotide changes at the target sites and thereby alter specific amino acid residues, and may facilitate precise engineering of plant *CDSs*. Taken together, our findings on *Os*CDS1 provide a high-resolution framework for future investigation and precise genome editing of *CDS* homologs in crops for agronomic improvement.

## Methods

### Protein expression and purification

Codon-optimized cDNA of *Oryza sativa* CDS1 (*Os*CDS1, UniProt ID: Q5JLS4, NCBI Reference Sequence: NP_001044302.1), fused with segments encoding 3×Flag tag at the N-terminal region and a twin-Strep tag at the C-terminal region, was synthesized (GenScript) and further cloned into a pFastBac1 vector between the restriction sites of BamHI and EcoRI. The site-directed mutants and the C-terminal truncation mutants were generated using the QuikChange method and verified by sequencing. The other mutants (LL4 truncation mutants, *rbl1* and *rbl1*^Δ12^) were constructed through mutagenesis by GenScript.

Recombinant baculovirus was amplified following the instructions in the manual of Bac-to-Bac baculovirus expression system (Gibco). For protein expression, Sf9 cells were cultured at a density of 1.5 ×10^6^ cells per ml and infected the next day with the P3 baculovirus at a density of ∼3.0 ×10^6^ cells per ml. After being cultured for 72 h at 27 °C to express the target protein, the cells were harvested by centrifugation at 130 rpm. The cell pellets were frozen and stored at −80 °C.

All purification procedures were conducted at 4 °C or on ice. For the preparation of *Os*CDS1–DOPA or *Os*CDS1–CDP-DAG complexes, frozen cell pellets were resuspended in buffer A (50 mM HEPES pH 7.5, 300 mM NaCl, 10% [w/v] glycerol, and 1×protease inhibitor cocktail) and homogenized by a high-pressure homogenizer (ATS Engineering Limit) at 1,200 bar for 5 cycles. A 10% (w/v) Lauryl maltose neopentyl glycol (LMNG, NG310, Anatrace) stock solution was added to the cell lysate at a final concentration of 1% (w/v) and the membrane proteins were extracted and solubilized for 2 h. After centrifugation at 39,000 ×g (JL-25.50 rotor, Beckman) for 30 min, the supernatant was incubated with Streptavidin ST beads 4FF (Smart Lifesciences) for 1h and then loaded into a chromatography column. The beads were washed with 5 column volumes (CV) of buffer B (25 mM HEPES pH 7.5, 300 mM NaCl, 0.005% [w/v] GDN, and 50 mM MgCl_2_). The protein was eluted with 5 CV of buffer C (25 mM HEPES pH 7.5, 300 mM NaCl, 0.005% [w/v] GDN, 50 mM MgCl_2_, and 5 mM d-desthiobiotin) and then concentrated to ∼2 mg/ml using a 100-kDa molecular weight cutoff (MWCO) concentrator (Millipore). The protein was incubated with DOPA (840875P, Avanti Polar Lipids) or CDP-DAG (870520P, Avanti Polar Lipids) at a molar ratio of 1:10 for 1 h and then incubated with PMAL-C8 (P5008, Anatrace) at a weight ratio of 1:5 at 4 °C overnight. To remove the detergent, 30 mg Bio-Beads SM-2 (Bio-Rad) were added and the mixture was incubated for 1 h. After removing the beads, the protein was further purified by size-exclusion chromatography on a Superdex 200 Increase 10/300 GL column (GE Healthcare) with a gel filtration buffer (25 mM HEPES pH 7.5, 300 mM NaCl, and 50 mM MgCl_2_). The major peak fractions (∼12 ml) were collected and concentrated to ∼10 mg/ml for further cryo-EM sample preparation.

For the purification of *Os*CDS1 and the mutant proteins (except *Os*CDS1^strep_deletion^ and the CTD truncation mutants, see below) to be used in enzymatic activity assays, the Strep-tag purification procedures were identical to those described above, except that the buffers were slightly modified to adapt to the activity assay. Specifically, buffer A consisted of 50 mM Tris-HCl pH 8.0, 300 mM NaCl, 10% (w/v) glycerol, and 1×protease inhibitor cocktail; buffer B consisted of 25 mM Tris-HCl pH 8.0, 300 mM NaCl, and 0.02% (w/v) GDN; and buffer C consisted of 25 mM Tris-HCl pH 8.0, 300 mM NaCl, 0.02% (w/v) GDN, and 5 mM d-desthiobiotin. The target proteins in the GDN-containing buffer were directly used for enzymatic assays without further purification.

For activity assays on the CTD truncation mutants, the Twin-Strep tag was removed from the C-terminal regions of *Os*CDS1^strep_deletion^ and the CTD truncation mutants to eliminate potential interference with the enzymatic activity. For these constructs, Flag-tag purification was used instead. Buffer A consisted of 50 mM Tris-HCl pH 8.0, 300 mM NaCl, 10% (w/v) glycerol, and 1×protease inhibitor cocktail; buffer B consisted of 25 mM Tris-HCl pH 8.0, 300 mM NaCl, and 0.02% (w/v) GDN; and buffer C consisted of 25 mM Tris-HCl pH 8.0, 300 mM NaCl, 0.02% (w/v) GDN, and 0.5 mg/ml 3×Flag peptide.

### Cryo-EM sample preparation and data collection

For the samples of *Os*CDS1–DOPA and *Os*CDS1–CDP-DAG, 3 μl of each concentrated sample was loaded onto glow-discharged (60s with H_2_/O_2_) holey carbon grids (Quantifoil Cu 400 mesh, R1.2/1.3), blotted for 3 s with a double-layer filter paper and a blot force of 2 and then plunge-frozen in liquid ethane cooled by liquid nitrogen, using a Vitrobot Mark IV (Thermo Fisher Scientific) at 4 °C with 100% humidity. For preparation of the sample with ongoing catalytic reactions, 3 μl of concentrated *Os*CDS1–DOPA sample (∼10mg/ml) was first loaded onto the glow-discharged (60s with H_2_/O_2_) holey carbon grids (Quantifoil Cu 400 mesh, R1.2/1.3), followed by addition of 1 μl of 100 mM CTP (pH adjusted to 7∼8 using NaOH). The mixture was blotted for 3 s using double-layer filter paper with a blot force of 2 and then plunge-frozen in liquid ethane cooled by liquid nitrogen, using a Vitrobot Mark IV (Thermo Fisher Scientific) at 4 °C with 100% humidity. The catalytic reaction on the grid was allowed to proceed for about 7 seconds, including the blot time and machine operation time, before the grid was vitrified in liquid ethane.

For the cryo-EM sample of the *Os*CDS1–DOPA complex, data collection was performed on a 300 kV Titan Krios microscope (FEI) equipped with a Quantum energy filter and a Gatan K2 Summit direct detector camera (Gatan, Inc., Warrendale, PA) in super-resolution mode. Images (32 frames per movie file) were recorded by SerialEM, using the beam-image shift data collection methods^49^, with a magnification of 165,000 ×, physical pixel size of 0.82 Å, a slit width of 20 eV, a defocus range of −1.0 ∼ −2.0 μm, and a total dose of 60 e^-^/Å^2^.

For the sample of *Os*CDS1–CDP-DAG complex, the cryo-EM data were collected using a 300 kV Titan Krios microscope equipped with a Gatan K3 Summit direct detector camera (Gatan, Inc., Warrendale, PA) in super-resolution mode. The images were acquired by SerialEM, using the beam-image shift data collection methods^49^, with a magnification of 29,000 ×, a physical pixel size of 0.83 Å, a defocus range of −1.0 ∼ −2.0 μm, and a total dose of 60 e^-^/Å^2^.

For the on-grid catalytic reaction sample, data acquisition was conducted on a 200 kV JEOL CryoARM200 microscope equipped with an Omega energy filter and a Gatan K3 Summit direct detector camera and operated at 200 kV in low-dose mode, Cs 1.5mm, Cc 1.8mm. Images (32 frames per movie file) were recorded by using SerialEM with a magnification of 100,000 ×, a physical pixel size of 0.488 Å, a slit width of 20 eV, a defocus range of −1.0 ∼ −2.0 μm, and a total dose of 50 e^-^/Å^2^.

### Cryo-EM data processing

All cryo-EM data processing was performed using cryoSPARC (v4.2∼v4.6)^50^. For the *Os*CDS1–DOPA dataset, 2,999 movies were patch-motion corrected and patch-CTF corrected. Blob picker was first used and 3,102,180 particles were picked. After two rounds of 2D classification, 252,448 particles were used in topaz train and 2,845,266 particles were picked with higher accuracy and extracted using a box size of 256 pixels. After two rounds of 2D classification, 742,249 particles were selected for ab-initio reconstruction with the following parameters: 6 classes, 4 Å maximum resolution, 20 Å initial resolution, initial minibatch size of 900 and final minibatch size 3000. Among the six classes, one good class with 277,105 particles was selected and further processed using non-uniform refinement with *C*2 symmetry, yielding a cryo-EM map at 3.65 Å resolution. Subsequently, the previously reported seed-facilitated 3D classification strategy was applied to obtain more particles for 3D reconstruction from the raw particle pool^51^. In detail, the raw particles were sorted into 4 groups using the particle sets tool. A total of 277,105 seed particles were mixed with each particle group separately. Each group was then processed using heterogeneous refinement, with the map at 3.65 Å resolution and 5 junk volumes from the ab-initio reconstruction assigned as reference volumes. The good particles from each group were further combined and duplicated particles were removed, ultimately resulting in a final dataset containing 613,295 particles. Non-uniform refinement with the *C*2 symmetry imposed was applied to the 613,295 particles, yielding a density map at 3.38 Å resolution. Subsequently, iterative 3D classifications (ab-initio reconstruction or heterogeneous refinement) were further used to remove junk particles. Finally, a higher-resolution cryo-EM map was obtained at 3.09 Å with a total of 94,122 particles, using the non-uniform refinement with *C*2 symmetry. The data processing procedures are shown in Extended Data Figure 2.

For the *Os*CDS1–CDP-DAG dataset, 5,707 movies were patch-motion corrected and patch-CTF corrected. Blob picker was used first, and 2,029,812 particles were picked. After one round of 2D classification, 642,696 particles were used as template and 4,367,944 particles were picked with higher accuracy and extracted using a box size of 256 pixels. After two rounds of 2D classification, 1,075,581 particles were selected for ab-initio reconstruction with 6 classes. Among the 6 volumes, one good class with 340,394 particles was further processed using non-uniform refinement with *C*2 symmetry imposed, yielding a density map at 3.07 Å resolution. Subsequent seed-facilitated 3D classification resulted in a total of 753,837 particles, leading to a cryo-EM map at 2.70 Å resolution. Following iterative 3D classifications to remove junk particles, a high-quality set of 409,396 particles was obtained. These particles were extracted with a box size of 300 pixels and polished by reference motion correction, leading to a cryo-EM map at 2.61 Å resolution with *C*2 symmetry imposed and a map at 2.73 Å resolution with *C*1 symmetry. To analyze the flexibility of CTD, 3DVA was applied to the map with *C*1 symmetry using the simple output mode (Supplementary Video 1). Subsequently, to distinguish different conformations, the cluster output mode was applied with 3 clusters. The "CTD-extended" map at 2.82 Å resolution, which showed the most complete CTD density, was chosen for model building. The data processing procedures are shown in Extended Data Figure 3.

For the on-grid catalytic reaction dataset, 6,981 movies were patch-motion corrected and patch-CTF corrected. Blob picker and topaz train were used to obtain 2,532,836 particles and these particles were extracted with a box size of 512 pixels at bin2. Following multiple rounds of 2D classification, 110,361 particles were selected for ab-initio reconstruction with 3 classes. Among the 3 volumes, 57,815 particles from one good class were re-extracted with a box size of 512 pixels and were further processed using non-uniform refinement with *C*2 symmetry imposed, yielding a map at 3.29 Å resolution. Subsequent seed-facilitated 3D classification resulted in a total of 411,829 particles, leading to a cryo-EM map at 3.15 Å resolution. After iterative 3D classifications, 222,522 particles were kept, resulting in a cryo-EM map at 3.09 Å resolution with *C*2 symmetry. To analyze the conformational changes during the catalytic process, 3DVA was applied to the map at 3.09 Å resolution and the micelle was masked out to exclude its conformational changes. While the movie generated in the simple mode depicted the global conformational changes of the protein, the changes of density features in the active site of *Os*CDS1 are also clearly visible. Considering that the changes in the active site might be independent of the reaction timing, and to distinguish different conformations and enrich particles adopting similar conformations for obtaining high-resolution maps, the intermediate mode was further used with the output of 20 frames and particles from adjacent frames were merged using the job “remove duplicate particles”. After multiple rounds of iteration combining the simple mode and intermediate mode, two cryo-EM maps in dual-substrate-bound states and one map in a dual-product-bound state were obtained. The map for *Os*CDS1–CTP-PA_state 1_ was refined to 3.19 Å resolution using 73,780 particles with *C*2 symmetry imposed. The other map for *Os*CDS1–CTP-PA_state 2_ was refined to 3.14 Å resolution using 67,273 particles with *C*2 symmetry imposed. A third map for *Os*CDS1–CDP-DAG-PPi was refined to 3.18 Å resolution using 53,519 particles and also with *C*2 symmetry. To ensure the particles for the three distinct conformations are exclusive, overlapping particles were removed and non-uniform refinement was performed again. The resulting map for *Os*CDS1–CTP-PA_state 1_ was refined to 3.24 Å resolution using 46,437 particles with *C*2 symmetry imposed, the map for *Os*CDS1–CTP-PA_state 2_ was refined to 3.16 Å resolution using 54,168 particles with *C*2 symmetry imposed, and the map for *Os*CDS1–CDP-DAG-PPi remained unchanged. The data processing procedures are shown in Extended Data Figure 9; an example movie from 3DVA, showing conformational changes in the active site, is shown in Supplementary Video 2; and an example for the local density changes in 20 frames is shown in Supplementary Figure 4.

### Model building and refinement

The initial model of *Os*CDS1 predicted by AlphaFold 2^52^ was fitted into the map in ChimeraX^53^. Subsequently, the model was manually adjusted and refined in Coot (v.0.9.8.7)^54^, and then iteratively refined using the real-space refinement module in Phenix (v.1.20.1)^55^. All of the final refined models were validated with MolProbity^56^ in Phenix (v.1.20.1). All structures were visualized using ChimeraX (v.1.10)^49^. Due to the poor local density, the CTD structure was not modeled in *Os*CDS1–DOPA, *Os*CDS1–CTP-PA_state 1_, *Os*CDS1–CTP-PA_state 2_, and *Os*CDS1–CDP-DAG-PPi.

### Enzymatic activity assay with radioactive-labelled CTP

The enzymatic assay protocol was optimized based on the method described previously^25^. Briefly, for each independent sample, the 50-μl reaction mixture contained 2 mM [5-^3^H]-CTP (incorporated specific activity at 1.25 Ci mol^-1^, ART-0343, American Radiolabeled Chemicals), 6 mM DOPA (840875P, Avanti Polar Lipids), 50 mM Tris-HCl pH 8.0, 100 mM MgCl_2_, 1 mg ml^-1^ bovine serum albumin, 3% β-DDM (D310, Anatrace) and 100 nM enzyme. After incubation at 20 °C for 30 min, the reaction was terminated by adding 180 μl of the chloroform/methanol/concentrated HCl (1:2:0.02, v/v/v) mixture, followed by addition of 60 μl of chloroform and 60 μl of 2 M KCl. The mixture was vortexed and then centrifuged for 5 min at 9,000 r.p.m. to separate the organic and aqueous phase. Subsequently, 80 μl of the organic phase was aspirated and then mixed with 100 μl of 2 M KCl to further remove water-soluble [5-^3^H]-CTP. After further centrifugation, 40 μl of the organic phase was aspirated and then mixed with 2 ml of OPTIPHASE HISAFE 3 scintillation cocktail liquid (Revvity). The sample signal was measured using a Hidex 300 SL liquid scintillation counter (Hidex).

For the reaction of the *Os*CDS1–DOPA complex with CTP, 3 μl of 10 mg/ml *Os*CDS1–DOPA complex sample and 1 μl of 90 mM [5-^3^H]-CTP (incorporated specific activity at 1 Ci mol^-1^, pH adjusted to 7∼8 using NaOH) were mixed to initiate the reaction on ice, simulating the cryo-EM sample preparation conditions. After the reactions were allowed to proceed for 0 to 300 s, they were stopped by adding 180 μl of the chloroform/methanol/concentrated HCl (1:2:0.02, v/v/v) mixture, followed by adding 46 μl of ddH_2_O, 60 μl of chloroform, and 60 μl of 2 M KCl. The subsequent steps were performed according to the standard protocol described above.

### Software tools

All quantification analyses and statistical tests were performed with GraphPad 10. Figure 3a was created by using BioRender. Figure 6a was created by using InDraw.

## Acknowledgements

The project is funded by the National Key R&D Program of China (2024YFA1306203), the National Natural Science Foundation of China (32430053), and the Strategic Priority Research Program of the Chinese Academy of Sciences (XDB1960000). We thank B.L. Zhu, X.J. Li, J.T. Yan, X.J. Huang, and other staff members at the Center for Biological Imaging (CBI), Chinese Academy of Sciences for the support in cryo-EM data collection; H.J. Zhang and Y. Zhao at the IBP radioactive isotope laboratory for the guidance in handling radiolabeled chemicals; L.L. Niu at the CAS Research Platform for Protein Sciences for the support in mass spectrometry analysis; G.T. Li and A. Bashir at Huazhong Agricultural University for reading the manuscript and helpful suggestions; and X.B. Liang for the assistance with sample preparation and data storage.

## Author information

### Contributions

Z.L. conceived and supervised the project. Y.Y. expressed and purified proteins, prepared cryo-EM samples, carried out cryo-EM data collection, processed cryo-EM data and performed the enzymatic assays. X.L. contributed to the enzymatic activity assay as well as structural and functional analysis. Y.Y. and Z.L. built and refined the atomic model, and analyzed the atomic structures. Y.Y. and Z.L. wrote the manuscript, and all authors are involved in revising the manuscript.

### Corresponding author

Correspondence to Zhenfeng Liu.

## Extended data figures

**Extended Data Figure 1.**
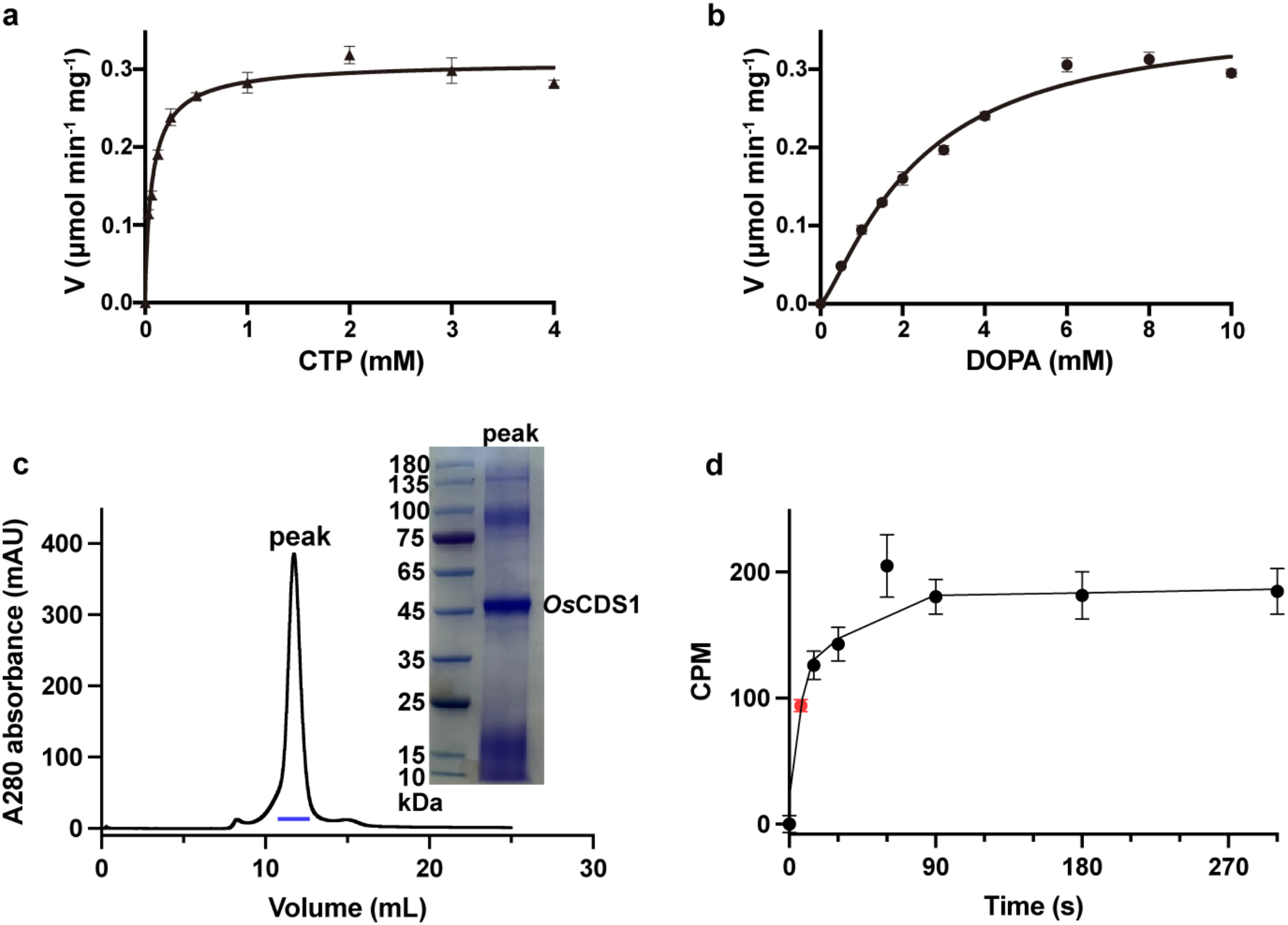
Biochemical characterization of *Os*CDS1. **a**, The CTP-dependent kinetic data measured in the presence of 6 mM DOPA. **b**, The DOPA-dependent kinetic data measured in the presence of 2 mM CTP. The error bars in **a** and **b** represent the standard error of the mean (s.e.m., n = 3 in **a** and n=4 in **b**). The data in **a** and **b** are fitted with the model of Hill equation. **c**, Representative size-exclusion chromatography (SEC) profile of *Os*CDS1 in PMAL-C8 used for cryo-EM sample preparation. The SDS-PAGE image of the peak fraction eluted from the size-exclusion column is shown on the right side. **d**, The temporal kinetics of the CDP-DAG synthesis reaction catalyzed by *Os*CDS1–DOPA (PMAL-C8) complex upon the addition of CTP. The sampling points are at 0, 7, 15, 30, 60, 90, 180 and 300 s. CPM, counts per minute of the radioactivity measured for the hydrophobic products extracted from the organic phase. The error bars represent the standard error of the mean (s.e.m., n = 3). The red point represents the time point of 7 s.

**Extended Data Figure 2.**
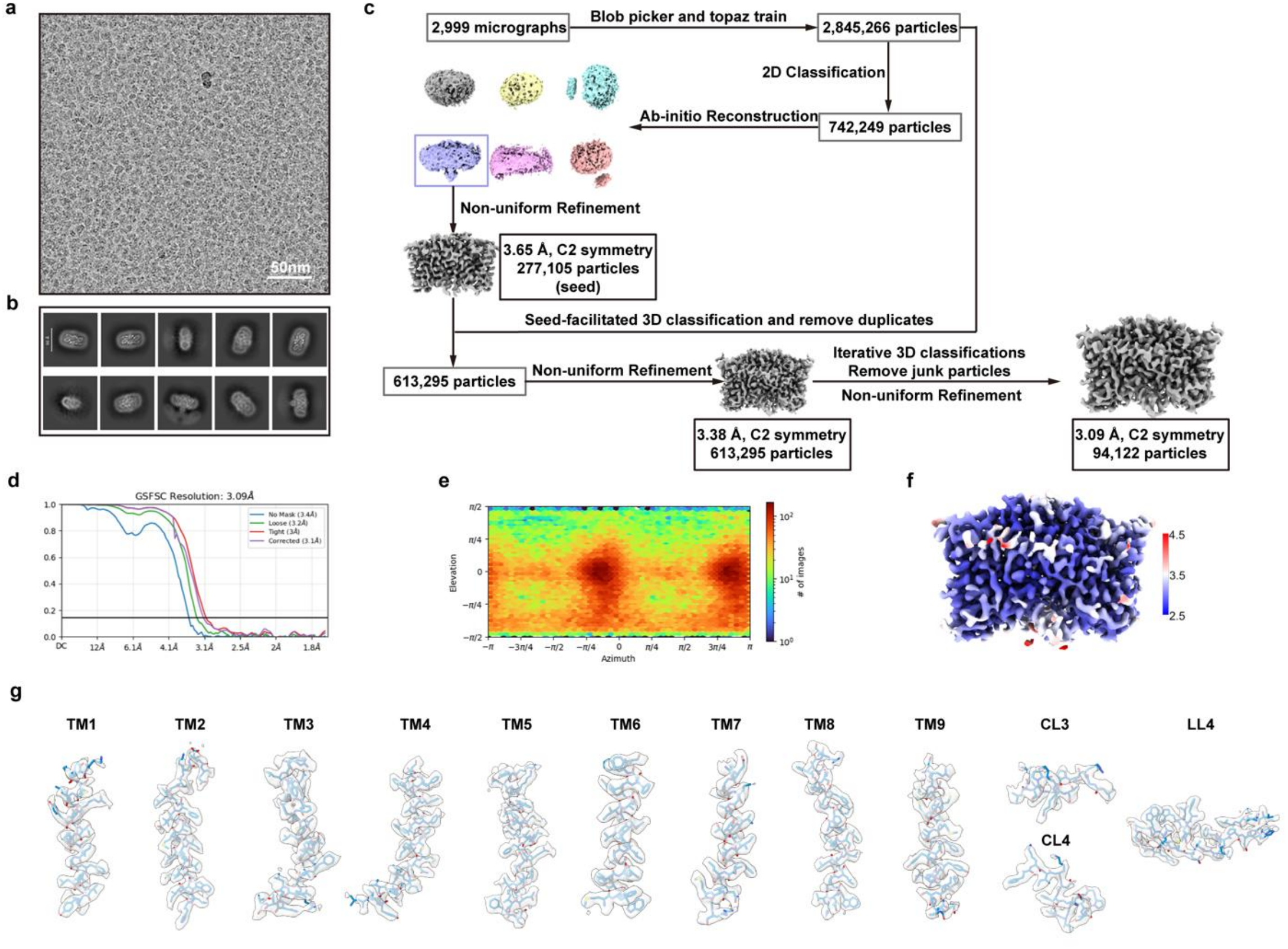
Cryo-EM data processing for *Os*CDS1–DOPA. **a**, A representative cryo-EM image of *Os*CDS1–DOPA. **b**, Representative 2D class images of *Os*CDS1–DOPA. **c**, Flow chart of the data processing procedure for *Os*CDS1–DOPA. **d**, The gold standard Fourier shell correlation (GSFSC) curves computed between two independent half maps without mask (No mask), with loose/tight mask (Loose, Tight) or through the correcting algorithm (Corrected). **e**, The angular distribution graph for the final cryo-EM map. **f**, Estimation of the local resolution of the final cryo-EM map. The unit for the numbers labeled on the right is Å. **g**, Representative cryo-EM densities of the transmembrane helices and loop regions in *Os*CDS1–DOPA.

**Extended Data Figure 3.**
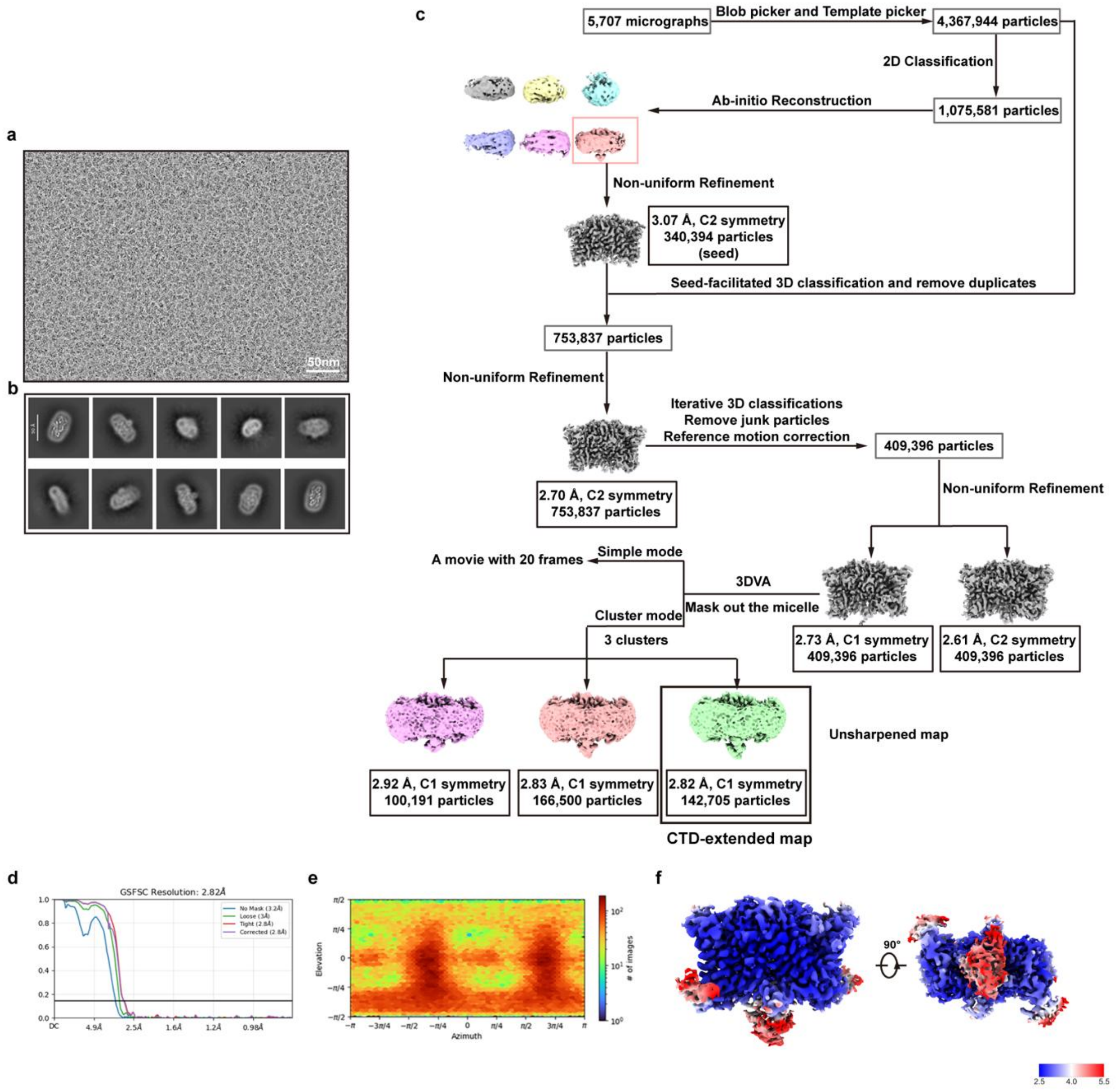
Cryo-EM data processing for *Os*CDS1–CDP-DAG. **a**, A representative cryo-EM image of *Os*CDS1–CDP-DAG. **b**, Representative 2D class images of *Os*CDS1–CDP-DAG. **c**, The flow chart of data processing procedure for *Os*CDS1–CDP-DAG. **d**, The gold standard Fourier shell correction (GSFSC) curves computed between two independent half maps without mask (No mask), with loose/tight mask (Loose, Tight) or through the correcting algorithm (Corrected). **e**, The angular distribution graph for the final cryo-EM map. **f**, Estimation of the local resolution of the final cryo-EM map. The unit for the numbers labeled on the bottom right side is Å.

**Extended Data Figure 4.**
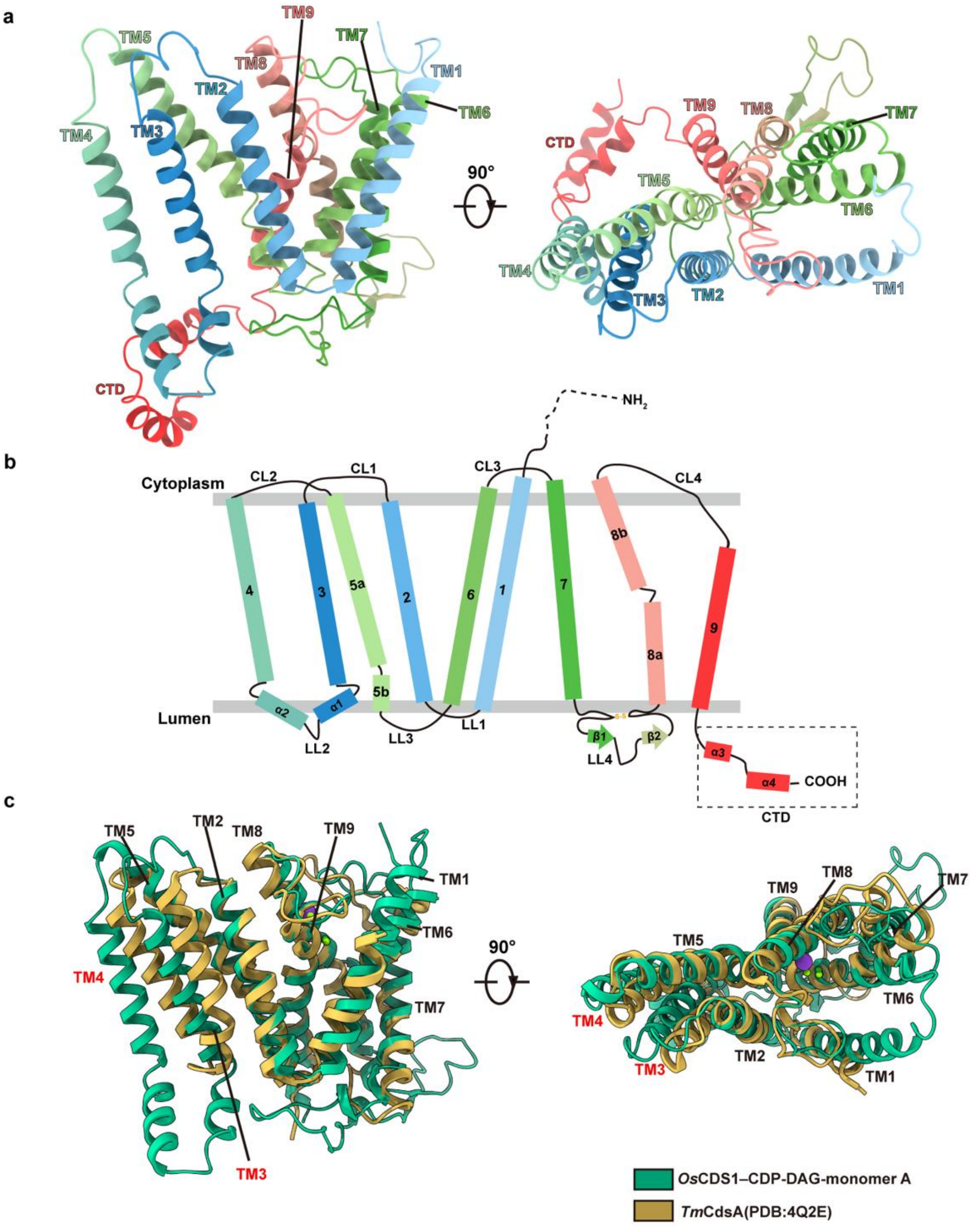
The overall topological structure of a *Os*CDS1 monomer. **a**, The cartoon model of the structure of a *Os*CDS1 monomer. **b**, A 2D topological structure of *Os*CDS1. **c**, Superposition of *Os*CDS1–CDP-DAG monomer with *Tm*CdsA monomer.

**Extended Data Figure 5.**
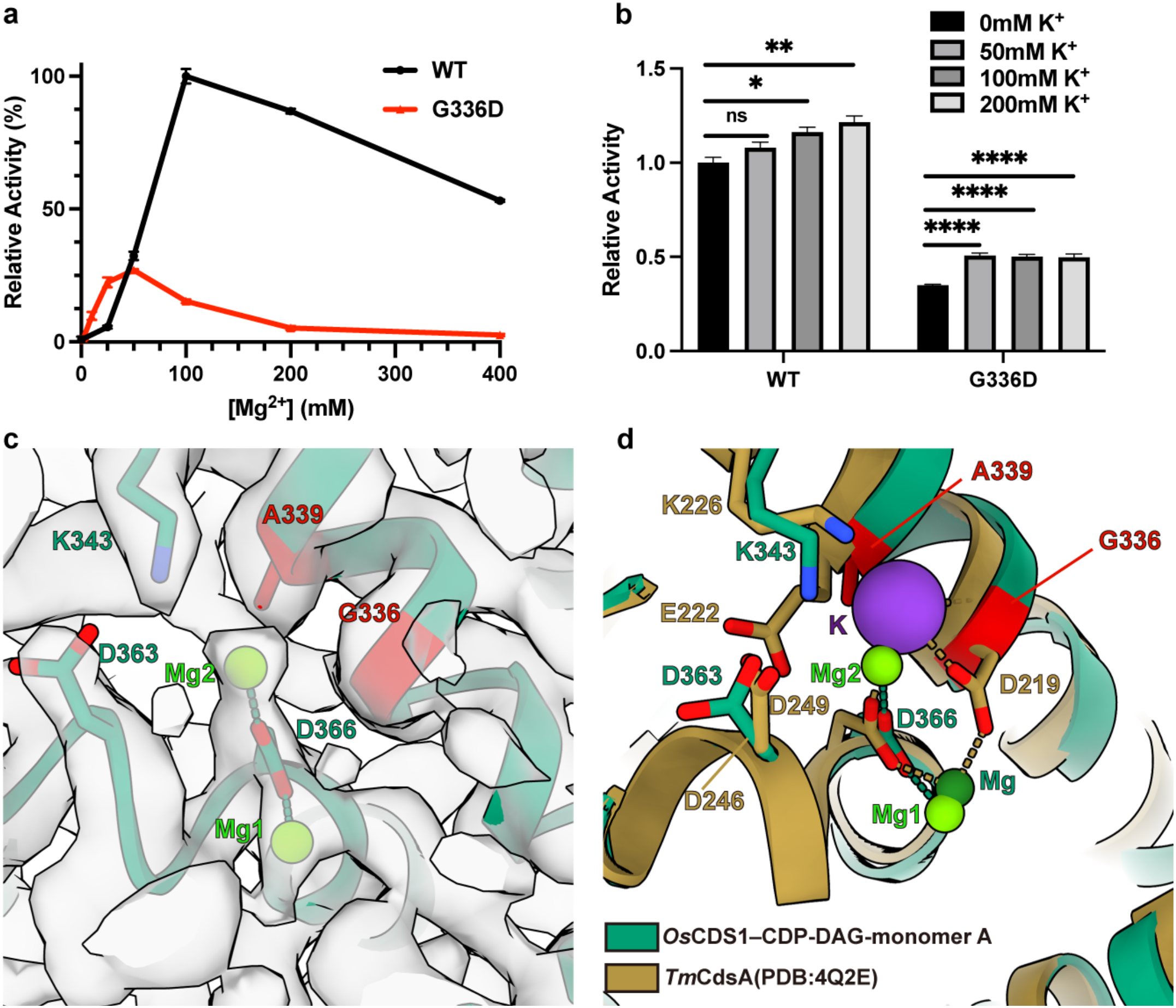
The metal ion-binding sites in *Os*CDS1. **a**, The Mg^2+^-dependent activities of the WT *Os*CDS1 and G336D mutant. The activity of WT *Os*CDS1 was measured in the presence of 0, 25, 50, 100, 200, 400 mM Mg^2+^, and the G336D mutant was measured in the presence of 0, 2, 10, 25, 50, 100, 200, 400 mM Mg^2+^. WT *Os*CDS1 exhibited the maximal activity at 100 mM Mg^2+^, and the optimal [Mg^2+^] for the G336D mutant decreased to 50 mM, implying a higher affinity of G336D for Mg²⁺. **b**, The activities of the WT *Os*CDS1 and G336D mutant in response to increasing [K^+^]. The WT *Os*CDS1 and G336D mutant were measured in the presence of 0, 50, 100, 200 mM K^+^. At the optimal [Mg²⁺], the effect of K^+^ simulation on enzymatic activity was less pronounced for WT *Os*CDS1 than for *Tm*CdsA^25^, peaking at 1.2-fold increase with 200 mM K^+^. In comparison, the G336D mutant showed a 1.5-fold activation across 50–200 mM K^+^, a slightly more pronounced sensitivity to K^+^ ion at substantially lower concentrations. The error bars in **a** and **b** represent the standard error of the mean (s.e.m., n = 3). The statistical analysis in **b** was carried out by using an ordinary one-way ANOVA with Dunnett’s multiple comparisons test. ns, no significance; *, P<0.05; **, P<0.01; ****, P<0.0001. **c**, Cryo-EM density features at the active site center of *Os*CDS1–CDP-DAG. Two Mg^2+^ ions were assigned in the active site. **d**, Superposition of the active sites of *Os*CDS1–CDP-DAG and *Tm*CdsA. Note that the sequence alignment in Supplementary Fig. 1 indicates that the K^+^-binding residues in *Tm*CdsA (Asp219 and Glu222) are substituted by glycine and alanine in *Os*CDS1 and other eukaryotic homologs.

**Extended Data Figure 6.**
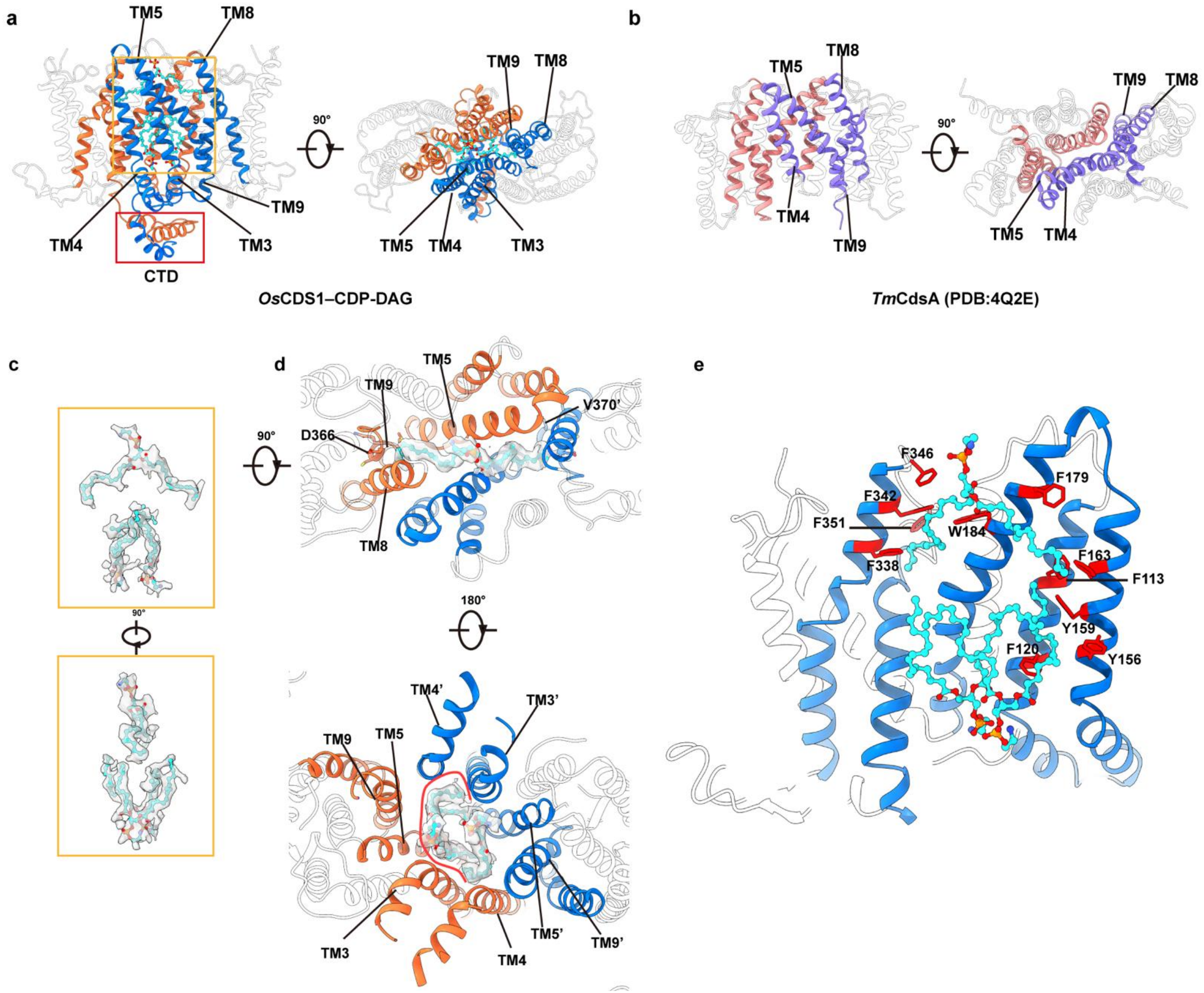
The dimerization interface of *Os*CDS1. **a** and **b**, The different dimerization interfaces of *Os*CDS1 (**a**) and *Tm*CdsA (**b**)**. c**, The cryo-EM densities of three phospholipid molecules at the central dimer interface of *Os*CDS1. **d**, The locations of phospholipid-binding sites at the dimer interface of *Os*CDS1 dimer viewed along the membrane normal from cytoplasmic and lumenal sides. **e**, The aromatic residues at the dimer interface of *Os*CDS1 interacting with the three phospholipid molecules. These residues (highlighted in red) are conserved in eukaryotic homologs but not in prokaryotic ones, as shown in Supplementary Fig. 1.

**Extended Data Figure 7.**
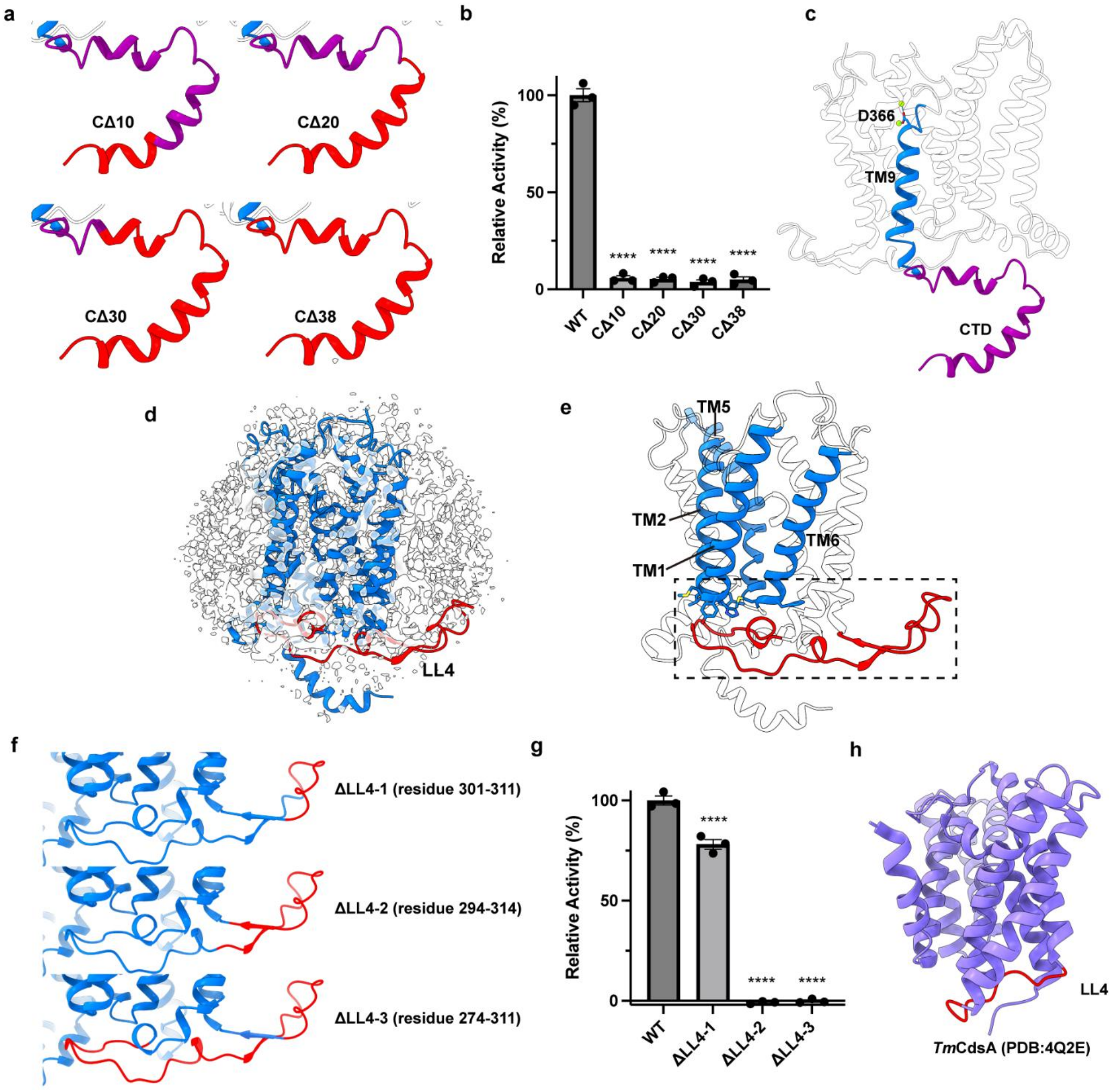
Functional characterization of the CTD and LL4 regions in *Os*CDS1. **a**, The truncated regions (in red) of CTD in the CΔ10, CΔ20, CΔ30, and CΔ38 mutants of *Os*CDS1. **b,** The activity of four different CTD-truncation mutants in comparison with the wild type (WT). Note that the Twin-Strep tag was removed from the C-terminal regions of CTD-truncation mutants and the WT to eliminate potential interference with the enzymatic activity. **c**, The relationship between the CTD and the active site-lining TM9 in *Os*CDS1. **d**, The location of LL4 in *Os*CDS1. LL4 is highlighted in red and the remaining parts of *Os*CDS1 are in blue. **e**, The structural role of LL4 in supporting the bottom region of the active-site cavity of *Os*CDS1. **f**, The truncated regions (in red) in the ΔLL4-1, ΔLL4-2, and ΔLL4-3 mutants. **g**, The activity of three different LL4-truncation mutants in comparison with WT. In panel **b** and **g**, the error bars represent the standard error of the mean (s.e.m., n = 3). The statistical analysis was carried out through an ordinary one-way ANOVA with Dunnett’s multiple comparisons test. ****, P<0.0001. **h**, The LL4 region in *Tm*CdsA.

**Extended Data Figure 8.**
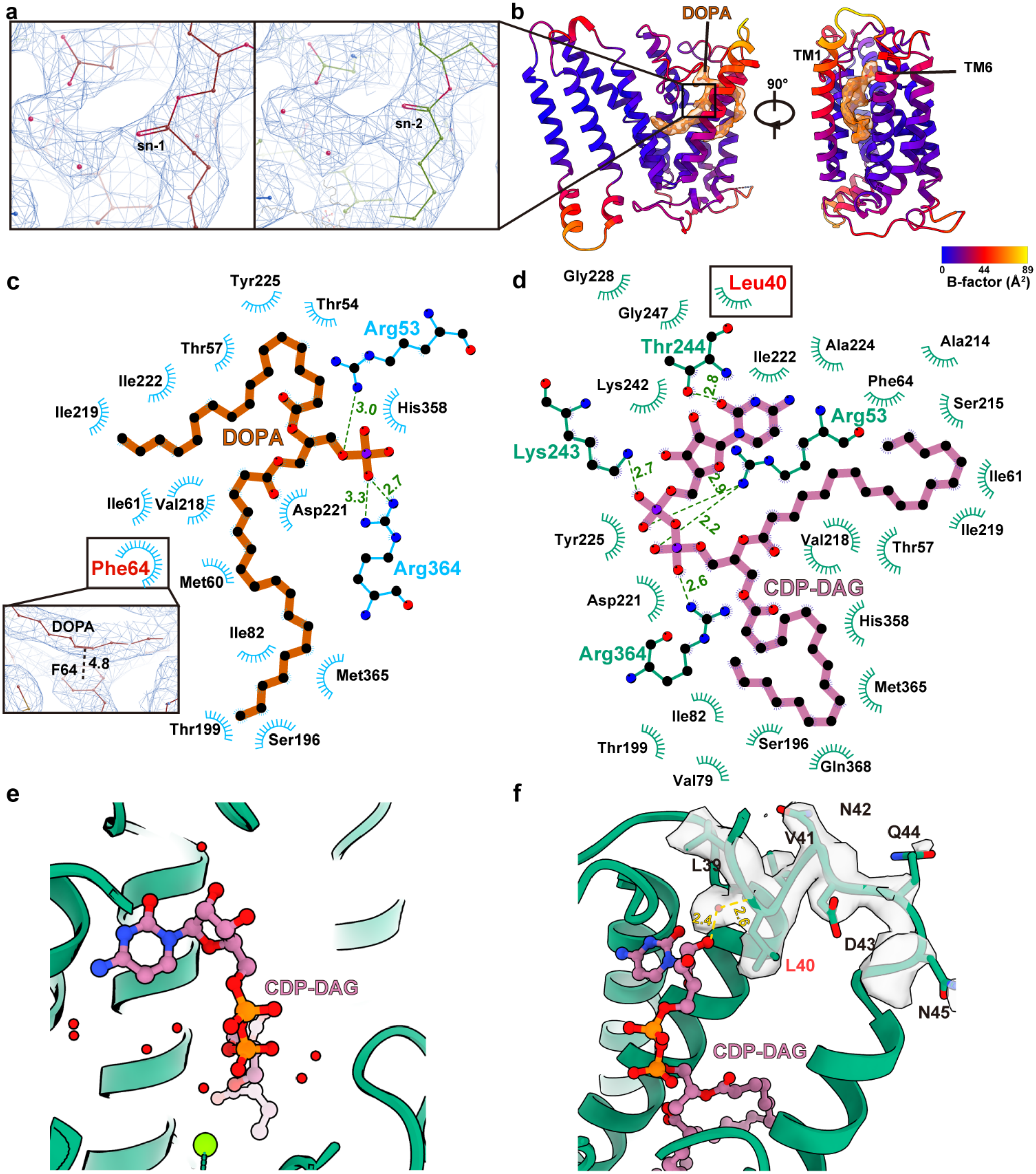
The binding sites of DOPA and CDP-DAG in *Os*CDS1. **a**, Fitting of *sn*-1 and *sn*-2 acyl chain models in the elongated density of *Os*CDS1–DOPA. **b**, The flexible regions of *Os*CDS1–DOPA indicated by the high B-factor (in red, orange and yellow). **c**, The interactions between DOPA and nearby amino acid residues as analyzed by LigPlot2. The close interaction between Phe64 and a double bond of *sn*-1 acyl chain in DOPA is shown in a black box. **d**, The interactions between CDP-DAG and nearby amino acid residues as analyzed by LigPlot2. **e**, The water molecules around the CMP group of CDP-DAG. **f**, The interaction between Leu40 and the CMP group of CDP-DAG. The unit for the numbers labeled nearby the dash lines in **c**, **d**, and **f** is Å.

**Extended Data Figure 9.**
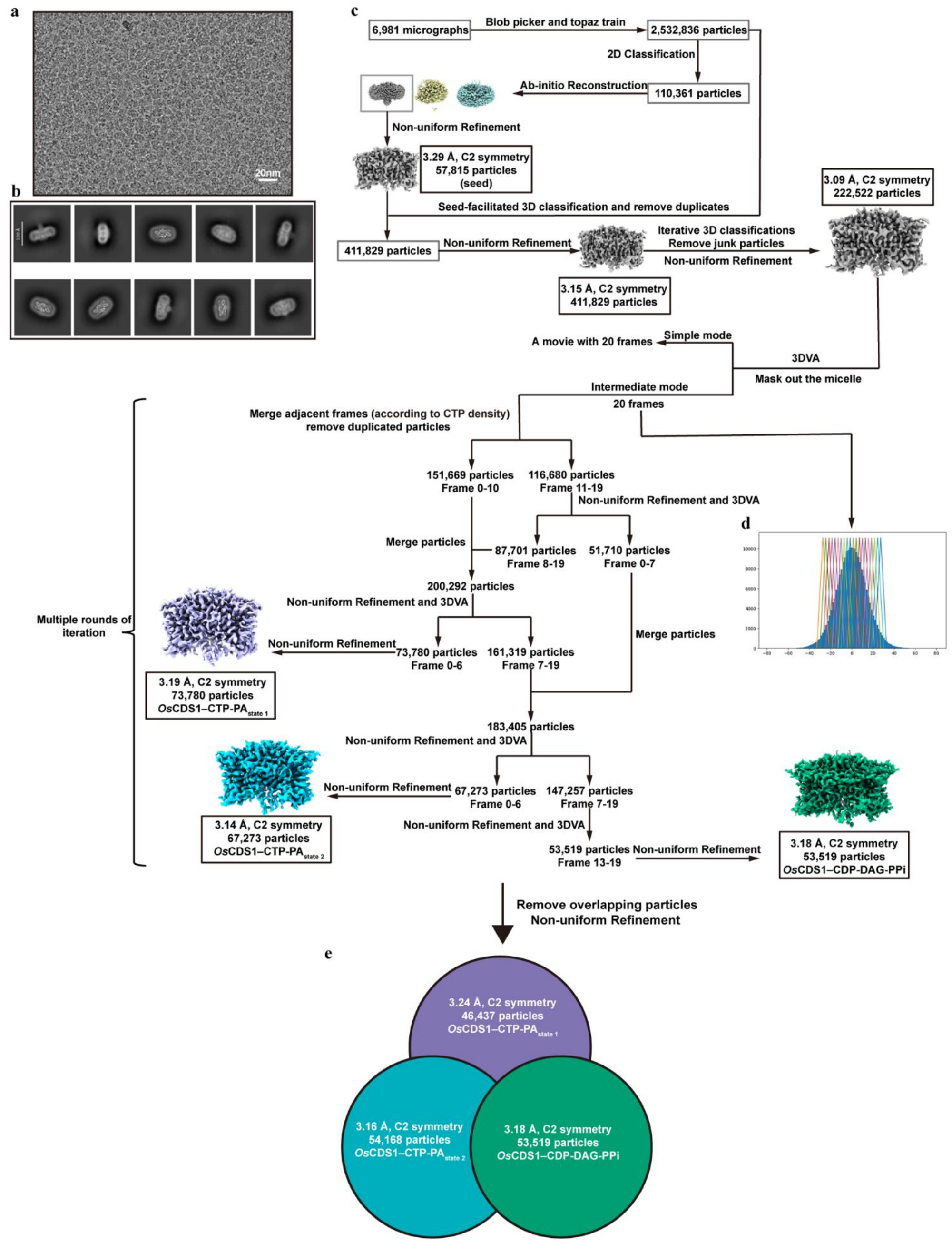
Cryo-EM data processing for the on-grid reaction mixture sample. **a**, A representative cryo-EM image of the on-grid reaction mixture sample. **b**, Representative 2D class images. **c**, A flow chart of the data processing procedure. **d**, A plot of particle distribution computed through the intermediate mode of 3DVA analysis. **e,** Particle counts for the three structures after removal of overlapping particles and the map resolutions obtained from non-uniform refinement with *C*2 symmetry imposed.

**Extended Data Figure 10.**
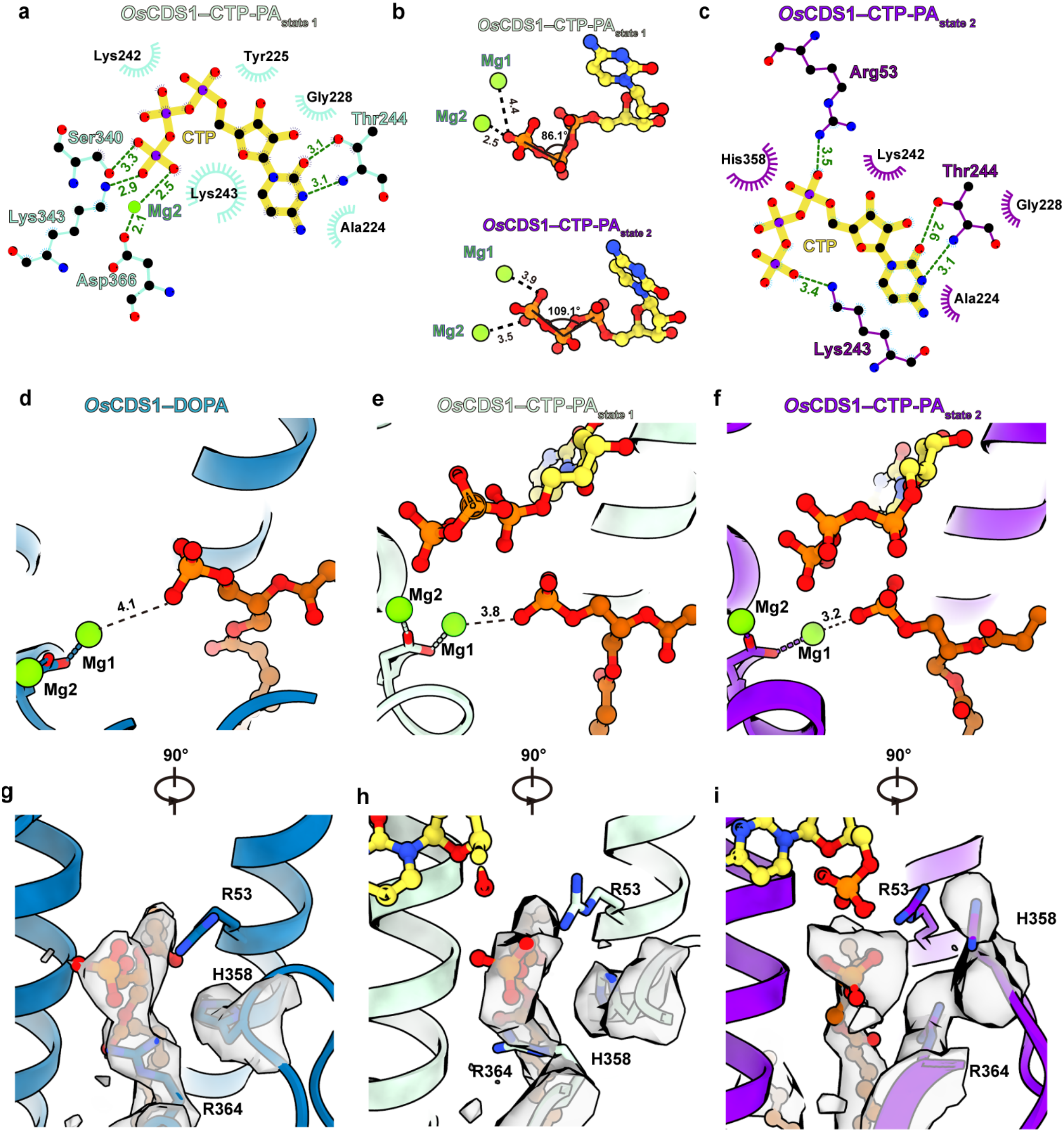
Conformational changes of *Os*CDS1 induced by CTP binding. **a**, The interactions between CTP and nearby amino acid residues in *Os*CDS1–CTP-PA_state 1_ as analyzed by LigPlot2. **b**, Conformational difference of the CTP molecules found in *Os*CDS1–CTP-PA_state 1 and_ *Os*CDS1–CTP-PA_state 2_. **c**, The interactions between CTP and nearby amino acid residues in *Os*CDS1–CTP-PA_state 2_ as analyzed by LigPlot2. **d-f**, The distances between the head group of PA and Mg1 in the structures of *Os*CDS1–DOPA (**d**), *Os*CDS1–CTP-PA_state 1_ (**e**), and *Os*CDS1–CTP-PA_state 2_ (**f**), respectively. **g-i**, Conformational changes of PA, Arg364, and His358 in the structures of *Os*CDS1–DOPA (**g**), *Os*CDS1–CTP-PA_state 1_ (**h**), and *Os*CDS1–CTP-PA_state 2_ (**i**), respectively. The cryo-EM densities of PA, Arg364, and His358 are shown as transparent surfaces superposed on the corresponding stick models. The unit for the numbers labeled nearby the dash lines in **a**-**f** is Å.

