## Supplementary Figures 1-4, Tables 1-4 and Video Legends for "Dynamic structural mechanism underlying biosynthesis of cytidine-diphosphate diacylglycerol by rice CDS1"

### Supplementary Information

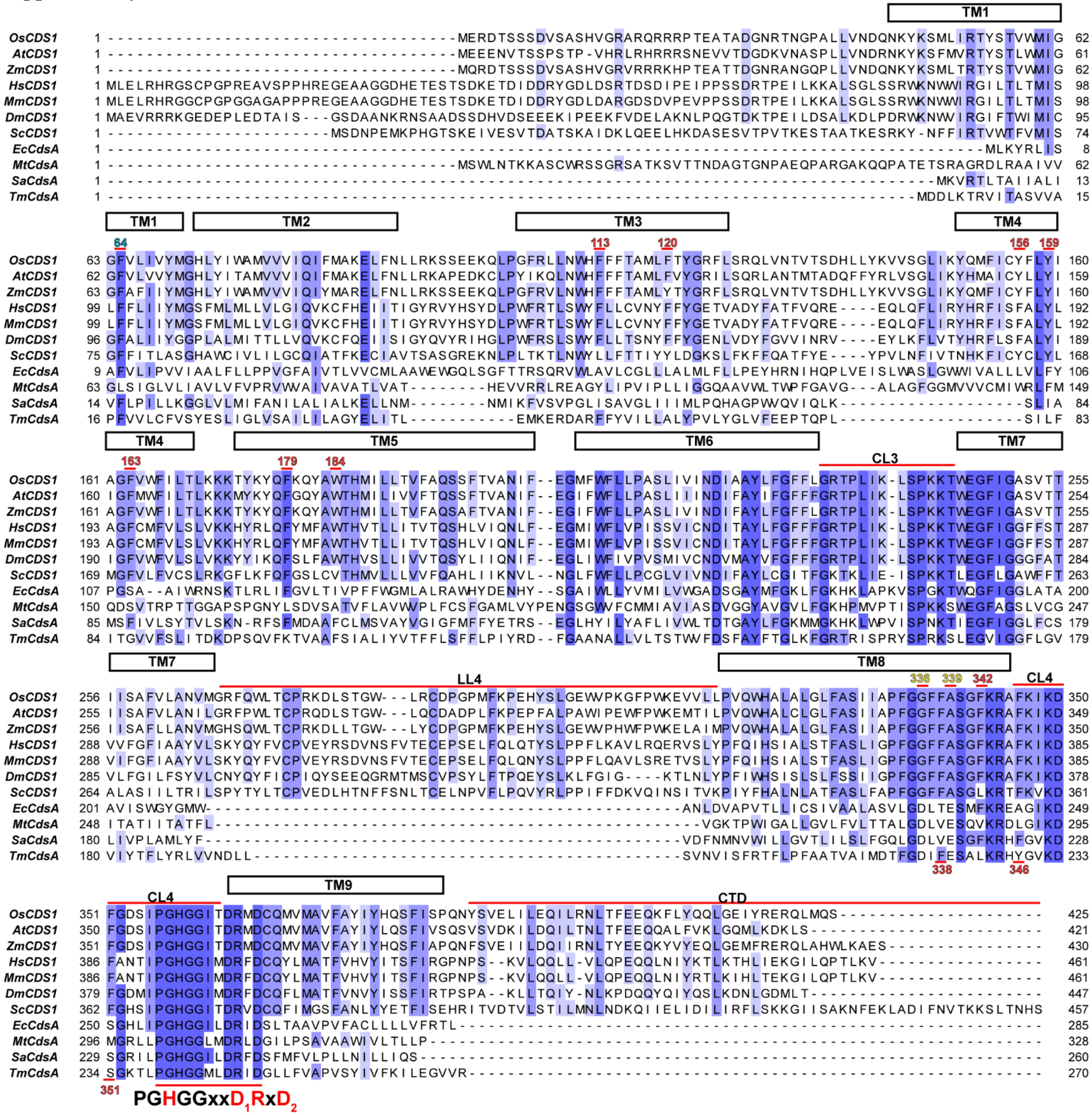

**Supplementary Figure 1. Sequence alignment of various eukaryotic CDS and prokaryotic CdsA homologs.** *Os*, *Oryza sativa*; *At, Arabidopsis thaliana*; *Zm, Zea mays*; *Hs, Homo sapiens*; *Mm, Mus musculus*; *Dm*, *Drosophila melanogaster*; *Sc*, *Saccharomyces cerevisiae*; *Ec, Escherichia coli*; *Mt, Mycobacterium tuberculosis*; *Sa*, *Staphylococcus aureus*; *Tm, Thermotoga maritima*. The amino acid residue (Phe64) potentially involved in recognizing the double bond in the fatty acyl chain of DOPA is highlighted by the blue label. The other aromatic residues involved in *Os*CDS1 dimerization, which are conserved in eukaryotic homologs but not in prokaryotic ones, are highlighted by the red labels. Gly336 and Ala339 (on TM8) located in the active site nearby Mg1 and Mg2 are highlighted by the yellow labels.

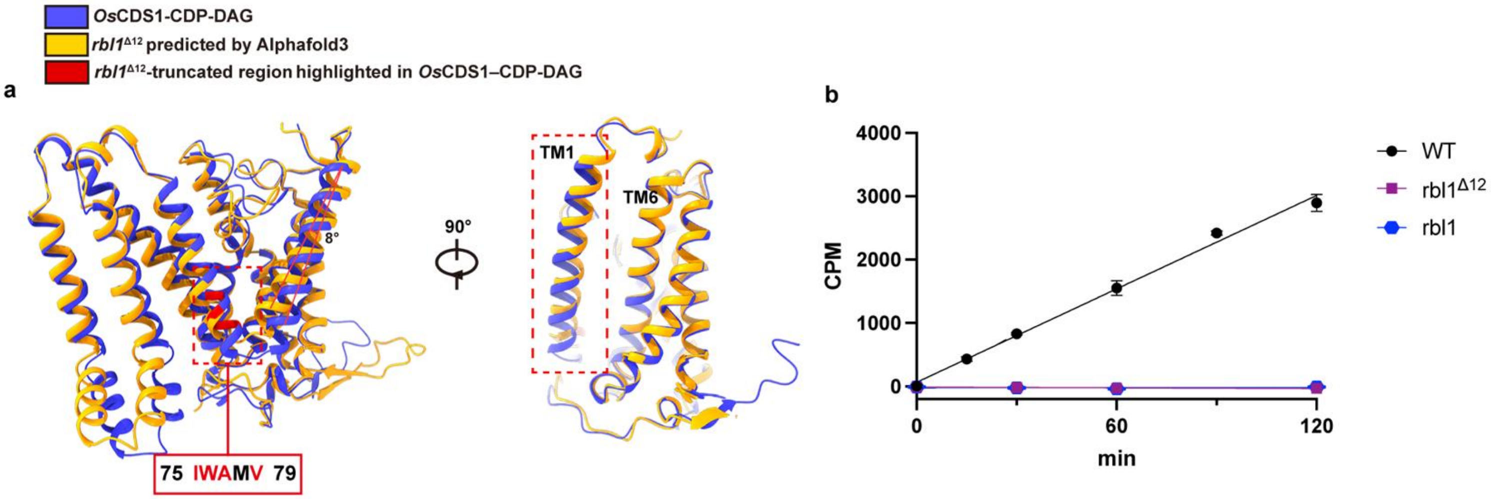

**Supplementary Figure 2. Functional characterization of the rbl1$^{\Delta 12}$ and rbl1 mutants. a**, The AlphaFold 3-predicted structure of the rbl1$^{\Delta 12}$ mutant in comparison with WT (*Os*CDS1–CDP-DAG). **b**, The temporal kinetics of the reaction product *Os*CDS1 (WT), rbl1 and rbl1$^{\Delta 12}$ proteins. CPM, counts per minute of the radioactivity measured for the hydrophobic products extracted in the organic phase. The error bars represent the standard errors of the mean values (s.e.m., n = 3).

```
OsCDS1      ------------------------------------------------------------------------------------------
OsCDS2      -----------------------------------------------------------------------------------------M   1
OsCDS3      -----------------------------------------------------------------------------------------M   1
OsCDS4    1 MAAAVATATTPAAAHLHHHHRHHRLPLLPS-------Q-----PRPRPTLRLRLL-----IPTPP----PLRR-LL-----R------RS  57
OsCDS5    1 -----------------------MVSLIS----AHLLSLPSSAPRSRPQSRPPLSPPAAAAAASCSFDLPRPRRLVADGSRRKGTMAAAI  63

OsCDS1    1 ------------MERDTSSSD--------VSASHVGRARQRRRPTEATADGNRTNGPALLVNDQNKYKSMLIRTYSTVWMIGGFVLIVYM  70
OsCDS2    2 PHVRSAAERDNGSGGDVTPGT--------PSPTHGARVRQRKRSSDAPSDVNKTNGANLLLNDQNKYKSMLIRTYSSLWMMAGFVFLIYM  83
OsCDS3    2 WILESPLLRDAGAAVLT-----------------GATALAVLRFWEE-------VG-NRALLDQKLCRKLV-------HITVGLVYFL--  57
OsCDS4   58 PLLAAAAVSADG-GGGGG---------------GGGEEAERKREKSRQLQKRVLVGVAIGV------------GAGGVVVAGGWVFAA-- 117
OsCDS5   64 PPEASGLAHDLGSAAVT-----------------AGVALALLRFFEE-------LA-KRGVFEQKLNRKLV-------HITIGMVFLL-- 119

OsCDS1   71 GHLYIWAMVVVI-----QIFMAKELFNLLRKSSEEK----------Q----------LPGFRLL---------------------NWHFF 114
OsCDS2   84 GHLYIWAMVVVI-----QIFMASELFNLLRKANEDR----------Q----------LPGFRLL---------------------NWHFF 127
OsCDS3   58 ----MWPLFSADDVYAPFLASLVIAFNIIKVTLIGLGIVKDDGVINSMTRNGDRRELLKGPLYY------ACA----------------- 120
OsCDS4  118 -------AVAAA-----VLAGAREYFGLVRGTA-GG----------GGT---------PPPRFVSRVCSAICALMPILTLYYGHMDVTVT 175
OsCDS5  120 ----FWPLFSS-GSYAPFLAAVAPGINIIRMLLLGLGVMKNEAMVKSMSRSGDPRELLKGPLYY------ATT----------------- 181

OsCDS1  115 FTAMLFTYGRFLSRQ------LVNTVT-------SDHLLYKVVSGLIKYQMFICYFLYIAGFVWFILTLKKKTYKYQFKQYAWTHMILLT 191
OsCDS2  128 FTAMLFAYGRFLSRQ------LVNTVT-------SDKLLYKLVSGLIKYQMFICYFLYIAGFVWFILTLKKKAYKYQFSQYAWTHMILLM 204
OsCDS3  121 ---ITL------------------------------------------------------------------------------------ 123
OsCDS4  176 FSAFLIAISLLLQRGNPRFAQLTSSVFGLFYCGYLPSFWVKLRSGLAAPALNTICVLPEIAYSWPILL---------GGQAHWTV----- 251
OsCDS5  182 ---ITF------------------------------------------------------------------------------------ 184

OsCDS1  192 VFAQSSFTVANIFEGMFW-----FLLPASLIVINDIAAYLFGFFLGRTPLIKLSPKKTWEGFIGASVTTIISAFVLANVMGRFQWLTCPR 276
OsCDS2  205 VFAQSSFTVANIYEGMFW-----FLLPASLIAINDVAAYFFGFFFGKTPLIKLSPKKTWEGFLGASVTTMLSAFVLANFMGHFQWLTCPR 289
OsCDS3  124 ------------ATVIFWRTSPISIAVICNLCAGDGVADIAGRRFGHVKL-PYNPDKSYAGSIAMFLAGFLASILYMCYFHLFGFVEESW 200
OsCDS4  252 --------------GLVATLISI-----SSIIAADTSAFLCGRAFGRTPLTDISPKKTLEGALAGLTGCVLTTVLLSSVL---------- 312
OsCDS5  185 ------------ATSIFWRTSPIAIALICNLCAGDGIADIVGRRLGQEKL-PYNPNKSYAGSIAMALAGFMASIGYMHYFQSFGFIEESW 261

OsCDS1  277 KDLSTGWLRCDPGPMFKPEHYSLGEWVPKGFPWKEVVLLPVQWHALALGLFASIIAPFGGFFASGFKRAFKIKDFGDSIPGHGGITDRMD 366
OsCDS2  290 KDLSTGWLHCDPGSIFTPESYDLPGWI----PWREVAIMPIQWHALALGLFASIIAPFGGFFASGFKRAFKFKDFGDSIPGHGGFTDRMD 375
OsCDS3  201 -SMVIAFGVTSL-------AAAIVESLPISTRLDDNLTVP--LASVLVGVLVFY--------YTGAR------NLCCMSADSSDISALVQ 266
OsCDS4  313 -------------------------------HWPRSL-----LSATAYGILIFLGSLFGDLVESLIKRDAGVKDSGSLIPGHGNLF---- 362
OsCDS5  262 -SLAFGFLVVSV-------TAALVESHPISTHLDDNLTVP--LTSFLVGSLVF------------------------------------- 304

OsCDS1  367 CQMVMAVFAYIYHQSFISPQNYSVELILEQILRNLTFEEQKFLYQQLGEIYRERQLMQS                                425
OsCDS2  376 CQMVMAVFAYIYYQSFVMVQDLSVETIMEQILRNLTFEEQHDLYEQLGKLLTRGN----                                430
OsCDS3  267 NQMVLDRF---------------------------------------------------                                274
OsCDS4      -----------------------------------------------------------
OsCDS5      -----------------------------------------------------------
```

**Supplementary Figure 3. Sequence alignment of the CDS orthologs in *Oryza sativa.*** The gene IDs for *Os*CDS1-5 are LOC_Os02g05320, LOC_Os01g55360, LOC_Os11g01450, LOC_Os02g03460, and LOC_Os01g61560, respectively. The sequence identities of *Os*CDS1 with *Os*CDS2, *Os*CDS3, *Os*CDS4, and *Os*CDS5 are 78.9%, 15.8%, 29.4%, and 18.4%, respectively.

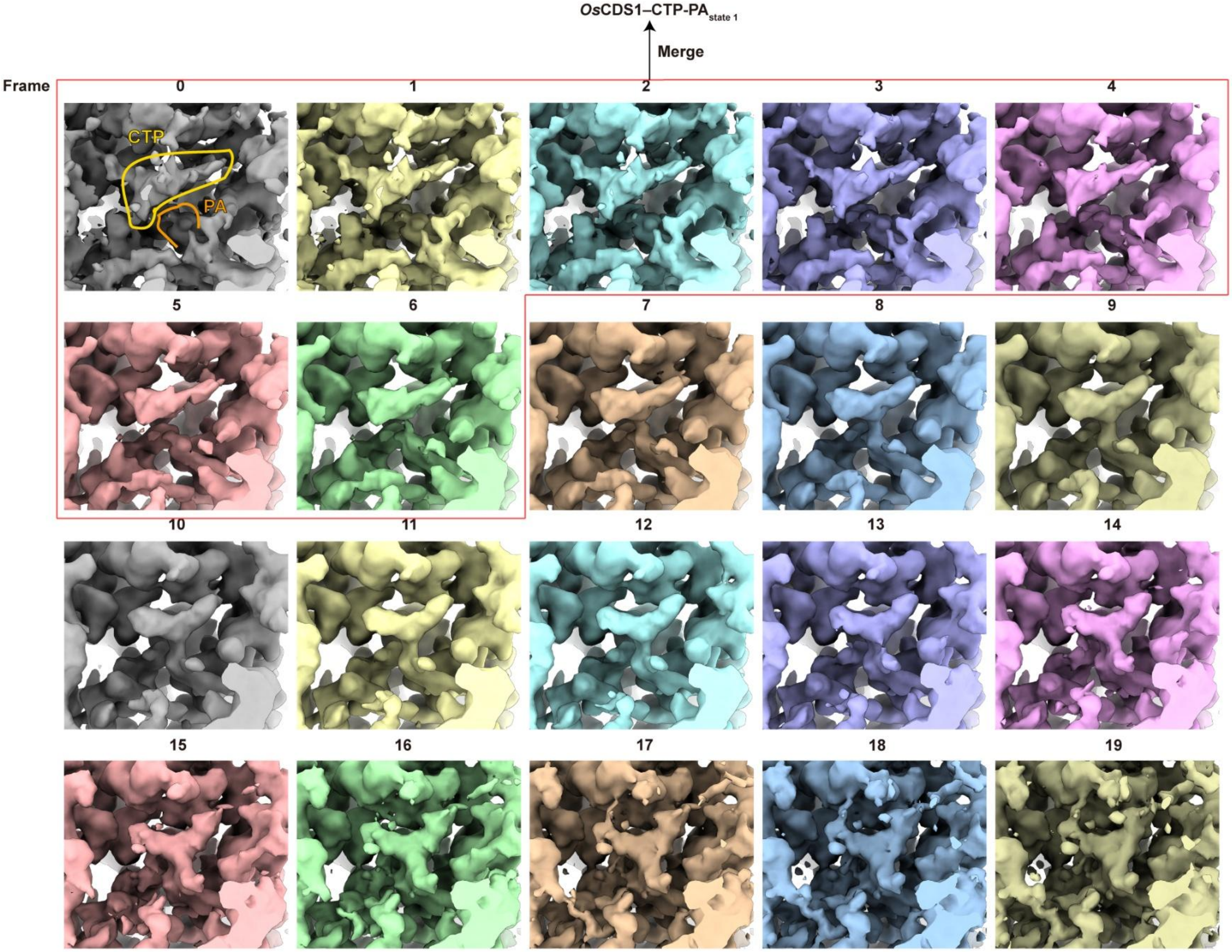

**Supplementary Figure 4. Local density for the active site from 3DVA simple mode.** The 20 frames were generated using 3DVA (simple mode) from the 200,292-particle dataset shown in Extended Data Figure 9. Based on the local changes, particles (generated using the intermediate mode) from frame 0-6 were merged to obtain the map for *Os*CDS1-CTP-$PA_{\text{state 1}}$. The maps for *Os*CDS1-CTP-$PA_{\text{state 1}}$ and *Os*CDS1-CDP-DAG-PPi were obtained using the same approach.

**Supplementary Table 1. The kinetic parameters of *Os*CDS1 in comparison with those of *Tm*CdsA**

| Enzyme | CTP Dependence | | | PA Dependence | | |
|---|---|---|---|---|---|---|
| | $V_{max}$ ($\mu mol\ min^{-1}\ mg^{-1}$) | $K_{half}$ (mM) | Hill coefficient | $V_{max}$ ($\mu mol\ min^{-1}\ mg^{-1}$) | $K_{half}$ (mM) | Hill coefficient |
| *Os*CDS1 | 0.31 ± 0.01 | 0.07 ± 0.01 | 0.88 ± 0.14 | 0.37 ± 0.04 | 2.36 ± 0.45 | 1.3 ± 0.2 |
| *Tm*CdsA | 1.52 ± 0.11 | 1.82 ± 0.19 | 1.7 ± 0.2 | 2.55 ± 0.34 | 0.22 ± 0.07 | 1.2 ± 0.4 |

Data for *Tm*CdsA are from those reported previously in the literature[1].

### Supplementary Table 2. Cryo-EM data collection, refinement and validation statistics

| | *Os*CDS1–DOPA<br>(EMDB-84510)<br>(PDB 47LS) | *Os*CDS1–CDP-DAG<br>(EMDB-85806)<br>(PDB 49CX) | *Os*CDS1–CTP-$PA_{state\ 1}$<br>(EMDB-84511)<br>(PDB 47LT) | *Os*CDS1–CTP-$PA_{state\ 2}$<br>(EMDB-84512)<br>(PDB 47LU) | *Os*CDS1–CDP-DAG-PPi<br>(EMDB-84513)<br>(PDB 47LV) |
|---|---|---|---|---|---|
| **Data collection and processing** | | | | | |
| Magnification | 165,000 | 29,000 | 100,000 | 100,000 | 100,000 |
| Voltage (kV) | 300 | 300 | 200 | 200 | 200 |
| Electron exposure (e–/$Å^2$) | 60 | 60 | 50 | 50 | 50 |
| Defocus range (μm) | -1.0 ~ -2.0 | -1.0 ~ -2.0 | -1.0 ~ -2.0 | -1.0 ~ -2.0 | -1.0 ~ -2.0 |
| Pixel size (Å) | 0.82 | 0.83 | 0.488 | 0.488 | 0.488 |
| Symmetry imposed | *C*2 | *C*1 | *C*2 | *C*2 | *C*2 |
| Initial particle images (no.) | 2,845,266 | 4,367,944 | 3,080,219 | 3,080,219 | 3,080,219 |
| Final particle images (no.) | 94,122 | 142,705 | 46,437 | 54,168 | 53,519 |
| Map resolution (Å) | 3.09 | 2.82 | 3.24 | 3.16 | 3.18 |
| FSC threshold | 0.143 | 0.143 | 0.143 | 0.143 | 0.143 |
| **Refinement** | | | | | |
| Initial model used (PDB code) | AlphaFold 2 | 47LS | 47LS | 47LS | 47LS |
| Model resolution (Å) | 3.4 | 3.1 | 3.7 | 3.7 | 3.7 |
| FSC threshold | 0.5 | 0.5 | 0.5 | 0.5 | 0.5 |
| Map sharpening *B* factor ($Å^2$) | -112.1 | -103.9 | -106 | -110.3 | -110.1 |
| Model composition | | | | | |
| Non-hydrogen atoms | 5755 | 6719 | 5687 | 5689 | 5697 |
| Protein residues | 670 | 776 | 656 | 656 | 658 |
| Ligands | 9 | 9 | 11 | 11 | 11 |
| *B* factors ($Å^2$) | | | | | |
| Protein | 25.53 | 35.12 | 31.14 | 36.12 | 25.89 |
| Ligand | 23.11 | 24.56 | 35.70 | 43.00 | 30.77 |
| R.m.s. deviations | | | | | |
| Bond lengths (Å) | 0.007 | 0.006 | 0.007 | 0.005 | 0.005 |
| Bond angles (°) | 1.054 | 0.997 | 1.052 | 0.966 | 0.967 |
| Validation | | | | | |
| MolProbity score | 1.73 | 1.55 | 1.82 | 1.58 | 1.77 |
| Clashscore | 6.43 | 5.02 | 9.29 | 6.51 | 6.58 |
| Poor rotamers (%) | 0 | 0.15 | 0 | 0 | 0 |
| Ramachandran plot | | | | | |
| Favored (%) | 94.56 | 95.85 | 95.37 | 96.60 | 93.85 |
| Allowed (%) | 5.44 | 4.15 | 4.63 | 3.40 | 6.15 |
| Disallowed (%) | 0 | 0 | 0 | 0 | 0 |

**Supplementary Table 3. The buried surface area of *Os*CDS1 dimer compared with that of *Tm*CdsA dimer**

| | Buried surface area ($Å^2$) |
| --- | --- |
| *Os*CDS1 dimer (overall) | 3477.8 |
| TMD of *Os*CDS1 dimer | 2077.7 |
| CTD of *Os*CDS1 dimer | 1158.3 |
| The central lipid-involved interface of *Os*CDS1 dimer | 1674.4 |
| TmCdsA dimer (overall) | 1998.2 |

Buried surface areas (BSAs) were calculated in ChimeraX[2]. The overall BSA of the *Os*CDS1 dimer represents the surface area buried at the interface between the two monomers (residues 1-425 each). The BSAs of the TMD (residues 1-387) and the CTD (residues 388-425) were likewise calculated between the corresponding regions of the two monomers. The BSA of lipid-protein interface was calculated between one monomer (residues 1-425) and three PE molecules.

**Supplementary Table 4. The enzymatic activities of the active-site mutants of *Tm*CdsA and the corresponding sites in *Os*CDS1.**

| *Tm*CdsA mutants | Enzymatic activities relative to WT *Tm*CdsA | Corresponding residues in *Os*CDS1 |
| --- | --- | --- |
| D249A | 1.8% | D366 |
| D219A | 1.6% | G336 |
| D246A | 0.3% | D363 |
| D144A | 1.5% | D221 |
| E222A | 16.7% | A339 |
| K226A | 1.2% | K343 |
| K167A | 0.8% | K243 |
| R166A | 70.0% | K242 |

The enzymatic activity data were adapted from the literature[1].

### Supplementary Video Legends

**Supplementary Video 1.** The C-terminal domain of *Os*CDS1 exhibits high flexibility as revealed by the result of 3DVA analysis.

**Supplementary Video 2.** The dynamic changes of the cryo-EM densities of the substrate/product molecules in the active site of *Os*CDS1 at different states. The cryo-EM maps of *Os*CDS1 in complex with substrate/product molecules were resolved in the dataset collected with the on-grid catalytic reaction mixture.

**Supplementary Video 3.** A morph movie illustrating the putative conformational transitions of *Os*CDS1 during the catalytic reaction. The video starts with the DOPA-bound state and finish at the CDP-DAG-bound state, via two CTP-DOPA–bound states and one CDP-DAG–PPi–bound state. The structural models of the five different states are based on the cryo-EM structures of *Os*CDS1 in complex with DOPA, CTP and DOPA (states 1 and 2), CDP-DAG and PPi, and CDP-DAG.
